# Cell-free production and purification of eukaryotic proteins using *Xenopus* egg extracts

**DOI:** 10.64898/2026.12.28.777056

**Authors:** Xinyue Pei, Ling Jin, Muchen Liu, Xianrui Cheng

**Author notes:** These authors contributed equally: Xinyue Pei, Ling Jin. Correspondence: Xianrui Cheng.

## Abstract

Cell-free protein production offers rapid access to purified recombinant proteins for understanding eukaryotic biology. However, each cell-free platform works well for a limited range of protein targets. Developing complementary platforms can therefore expand the range of protein products available for diverse applications. *Xenopus* egg extracts are essentially undiluted cytoplasm from frog eggs and have been used primarily to reconstitute cellular processes such as mitosis. Egg extracts support protein biogenesis, a less widely appreciated capacity that had yet to be harnessed for preparative protein production. Here, we repurpose egg extracts for preparative-scale protein production, developing a workflow that yields purified recombinant proteins from DNA templates in five days. In small droplet reactions, egg extracts produced more green fluorescent protein than the tested commercial wheat germ and rabbit reticulocyte systems. Running a large number of small-droplet reactions in parallel increased the total protein output to preparative scale. Representative proteins obtained through this workflow showed motility or localization consistent with their known biological roles. This workflow makes *Xenopus* egg extracts a practical source of preparative quantities of purified recombinant eukaryotic proteins.

## Introduction

Humans and other eukaryotes share much of their core molecular machinery^1^, and reconstituting that machinery with purified eukaryotic proteins can reveal fundamental cellular mechanisms^2^. Cell-free protein synthesis systems provide rapid and convenient access to recombinant eukaryotic proteins, including proteins that are difficult to produce in living cells because they impair growth or survival^3^. However, each system can produce only a limited range of proteins in functional form and in quantities sufficient for multiple downstream experiments^4^. Switching to another system can overcome these limitations. For example, the G protein subunit Gαq aggregated in wheat germ extract, and rabbit reticulocyte lysate yielded soluble, properly folded Gαq^5^. In a separate comparison, wheat germ extract successfully expressed 10 human proteins that failed to express in *E. coli* lysate, and six other proteins showed the reverse pattern^6^. Therefore, developing new cell-free platforms that complement the capabilities of existing systems expands the range of proteins accessible at preparative scale.

Existing cell-free protein synthesis platforms include systems based on bacterial, archaeal, protozoan, fungal, plant, insect, and mammalian extracts^7–9^. A common characteristic of these platforms is that they do not retain the native cytoplasmic environment of their respective source cells because of dilution during preparation^9–11^. Dilution can alter protein synthesis^12^, folding^13^, and post-translational modification^14,15^, all of which can affect the yield and function of the target protein. Egg extracts from *Xenopus* frogs offer a complementary approach because they are prepared with essentially no dilution, preserving a near-native cytoplasmic environment^12,16–20^. These extracts support eukaryotic protein biogenesis, including translation, folding, post-translational modification, and multiprotein complex assembly. For example, one study found that egg extracts translated added mRNA encoding cathepsin D and the protein was correctly folded as indicated by a biochemical assay^21^. The same study also showed that influenza hemagglutinin underwent N-linked glycosylation, demonstrating that extracts added appropriate post-translational modifications to their protein products^21^. In addition to processing individual proteins, egg extracts can assemble multiprotein complexes. For instance, newly synthesized mouse immunoglobulin chains assembled into IgG tetramers containing two heavy and two light chains^21^. Finally, recombinant proteins produced in egg extracts can carry out their expected biological functions. For example, recombinant sea urchin cyclin B expressed from added mRNA induced mitosis in extracts, consistent with its expected function^22^. To date, *Xenopus* egg extracts have mainly been used for biochemical reconstitution^23–25^. Their capacity for protein biogenesis therefore offers an untapped opportunity to deliver preparative quantities of purified, functional recombinant proteins.

Here, we developed a *Xenopus* egg extract-based five-day workflow that yielded purified recombinant proteins at preparative scale (Figure 1A). We supplied extracts with in vitro-transcribed mRNA to launch protein production because they readily translate added mRNA^21,26^ but do not readily transcribe added DNA^27,28^. Using green fluorescent protein (GFP) as a model target, we first measured how long the extract sustained protein synthesis. We then benchmarked GFP production in *Xenopus* egg extract against that in two commercially available eukaryotic cell-free systems, rabbit reticulocyte lysate and wheat germ extract. To scale up production, we tested larger bulk reaction volumes and found that they yielded lower final GFP concentrations. We therefore ran many small-volume reactions in parallel and then pooled them for purification, achieving preparative-scale GFP production. Finally, we used the workflow to produce three representative recombinant eukaryotic proteins, purified them by affinity chromatography, and assessed their function by live imaging. This work repurposes *Xenopus* egg extract, a classic biochemical reconstitution system, as a cell-free protein production platform, expanding the options for obtaining functional protein reagents for the reconstitution and synthetic biology of eukaryotic systems.

**Figure 1.**
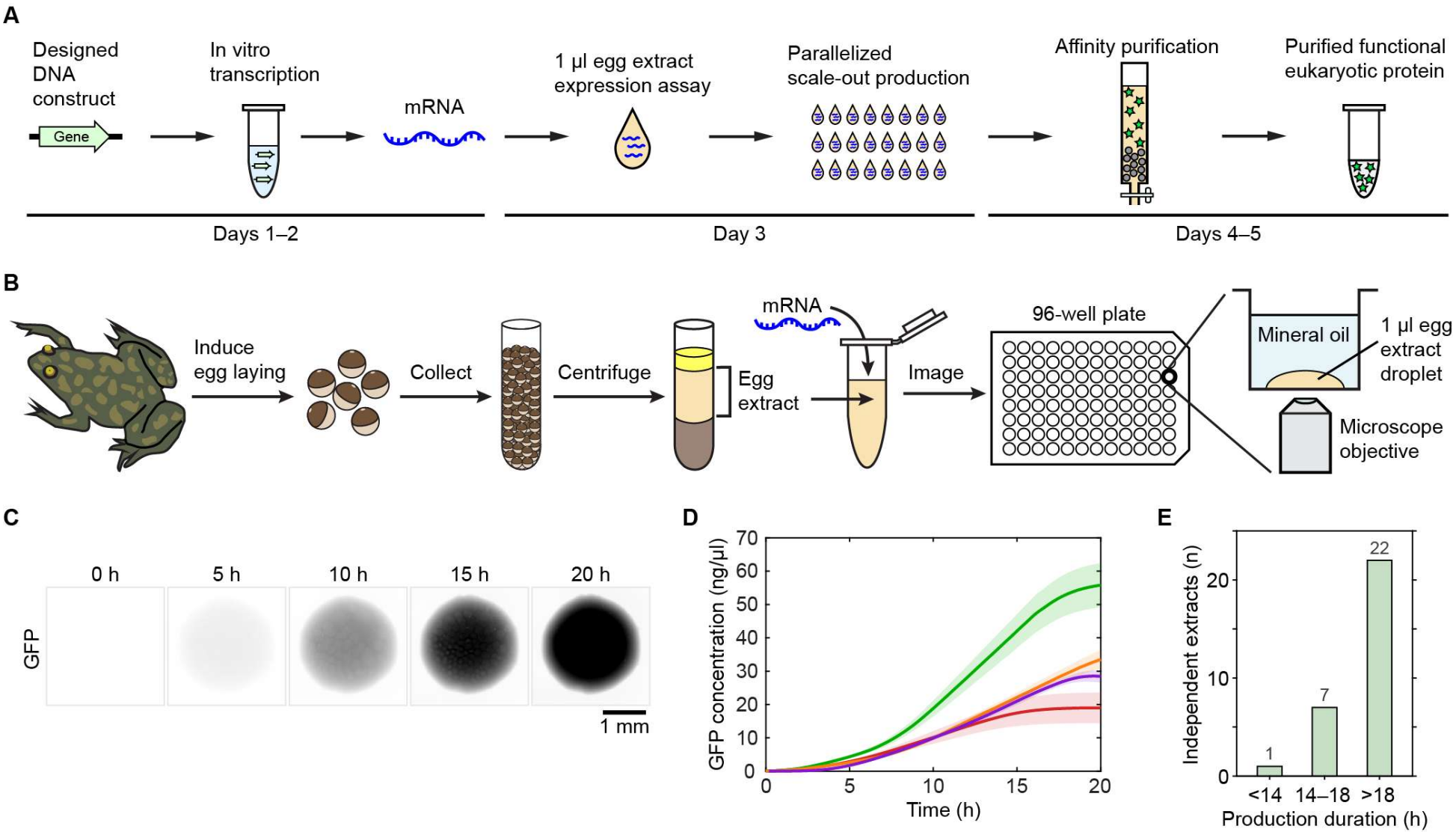
*Xenopus* egg extract preparative protein production work flow and small-volume GFP production assays. **(A)** Overview of the five-day workflow from DNA constructs to purified recombinant proteins. **(B)** Schematic of *Xenopus* egg extract preparation and imaging. **(C)** Time-lapse images of GFP production in a 1 µl egg extract droplet. Darker gray indicates higher GFP fluorescence intensity. **(D)** Example time courses of GFP production in 1 µl droplets from independent extract preparations. Each color represents one extract preparation. Solid lines indicate means of 3–5 technical replicates, and shaded regions indicate mean ± standard error of the mean (s.e.m.). **(E)** Distribution of GFP production duration in 30 independent extract preparations.

## Results

We chose cycling *Xenopus* egg extracts for protein production because they can remain biologically active over extended periods of time. These extracts carry out mitotic cell cycles continuously^22,29^ and support translation from added mRNA even four days into incubation^30^. This sustained translational capability suggested that short assays might underestimate achievable protein yields. We therefore characterized GFP production over 20 h in small cycling extract droplets (∼ 1 µl). We supplemented the extracts with GFP mRNA and monitored GFP accumulation using time-lapse microscopy (Figure 1B,C). GFP accumulated continuously (Figure 1D), and production lasted at least 14 h in 29 of 30 independent extracts (Figure 1E).

We benchmarked freshly prepared, never-frozen *Xenopus* egg extracts (XEE) against two commercially available eukaryotic cell-free protein synthesis systems: rabbit reticulocyte lysate (RRL) and wheat germ extract (WGE), both supplied frozen and thawed before use. We tested four independent XEE preparations to assess biological and preparation variability. RRL and WGE served as commercial references, each tested using one reaction mixture. This is because repeated reactions from the same commercial kit would assess reaction-to-reaction variability rather than the biological and preparation variability sampled by independent XEE preparations. In one-pot batch reactions without reagent replenishment or waste removal, GFP production lasted longer in egg extracts than in rabbit and wheat germ extracts, at mRNA input concentrations optimized for rabbit and wheat germ reactions (Figure 2A,B). Across the four XEE preparations, GFP yields at 20 h were approximately 15–63 times the RRL reference yield and 2–7 times the WGE reference yield (Figure 2A,B). We then determined how the GFP yield responded to the input mRNA dose. GFP yield in egg extracts continued to respond positively to mRNA input at or beyond 50 ng µl^−1^, whereas yields declined beyond 25 ng µl^−1^ in wheat germ extract and 50 ng µl^−1^ in rabbit reticulocyte lysate (Figure 2C). These results suggest that egg extracts in small volumes have compelling protein production capability. The estimated cost per µl of reaction was US$0.02 for XEE preparation, compared with commercial kit costs of US$0.19 for WGE and US$0.17 for RRL (Methods; Table S1).

**Figure 2.**
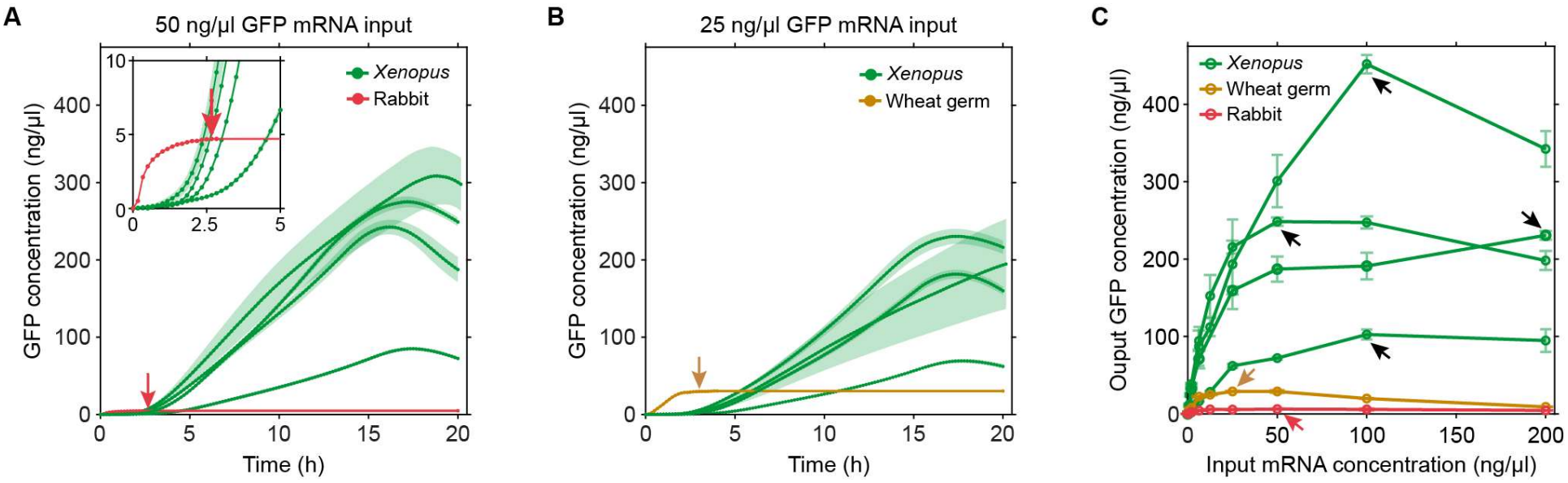
Comparison of GFP production in *Xenopus* egg extract, rabbit reticulocyte lysate, and wheat germ extract. **(A)** GFP production dynamics in *Xenopus* egg extract (XEE) and rabbit reticulocyte lysate (RRL) with 50 ng µl^−1^ GFP mRNA input. **(B)** GFP production dynamics in XEE and wheat germ extract (WGE) with 25 ng µl^−1^ GFP mRNA input. Red and brown arrows in panels A and B indicate the onset of production plateaus for RRL and WGE, respectively. **(C)** GFP yield as a function of GFP mRNA concentration, measured at 20 h. Arrows indicate the mRNA concentrations giving the highest GFP yields in XEE (black), WGE (brown) and RRL (red). Each XEE curve represents an independent extract preparation. In panels A and B, XEE measurements used four independent extract preparations, and each commercial reference used one reaction mixture divided into technical replicate droplets before incubation. Data points represent means of 2–6 technical replicates. Error bars and shaded regions indicate the standard error of the mean (s.e.m.).

*Xenopus* egg extracts can be prepared in large volumes^31^. To obtain preparative-scale quantities of protein, we first tested a range of bulk reaction volumes using egg extract supplemented with GFP mRNA. Endpoint GFP concentration declined as bulk reaction volume increased (Figure 3A). We therefore scaled up protein production by dividing a larger total volume of egg extract reaction mixture into uniformly sized droplets (∼1 µl), allowing many small reactions to run independently in parallel (Figure 3B). Droplets were generated using a dual-channel syringe pump and a T-junction readily assembled from commercially available tubing (∼US$2.7 in materials), then collected in PTFE tubing for incubation (Methods; Figure S1). To enhance translation within each droplet, we used a revised GFP-6His mRNA design that included a poly(A) tail (see Methods). After incubation, these droplets were recombined into bulk extracts, from which the expressed GFP was purified (Figure 3B). To determine whether this parallelization strategy preserved the protein production performance observed in small droplets, we compared the endpoint GFP concentration in a single 1 µl droplet reaction with that in a parallelized 1 ml reaction, both prepared from the same extract. The concentration in the parallelized reaction matched and sometimes exceeded that in the single droplet (Figure 3C). These results indicate that the parallelization strategy enabled scale-up of total protein output while retaining the performance of small-volume reactions. To demonstrate the complete workflow at preparative scale, we chose 1 ml of extract per parallelized run as a reference volume for reporting yield. At 10 ng µl^−1^ of GFP mRNA, we recovered an average of ∼70 µg of purified GFP per milliliter of extract, with ∼12% purity (Figure 3D; Figure S2A, B; Table S2). The estimated materials cost for one production run under these conditions was US$64.9 (see Methods), including US$19.89 for extract preparation (Table S3). Assuming 20 usable preparations per frog, this yield corresponds to an estimated 1.4 mg GFP per frog.

**Figure 3.**
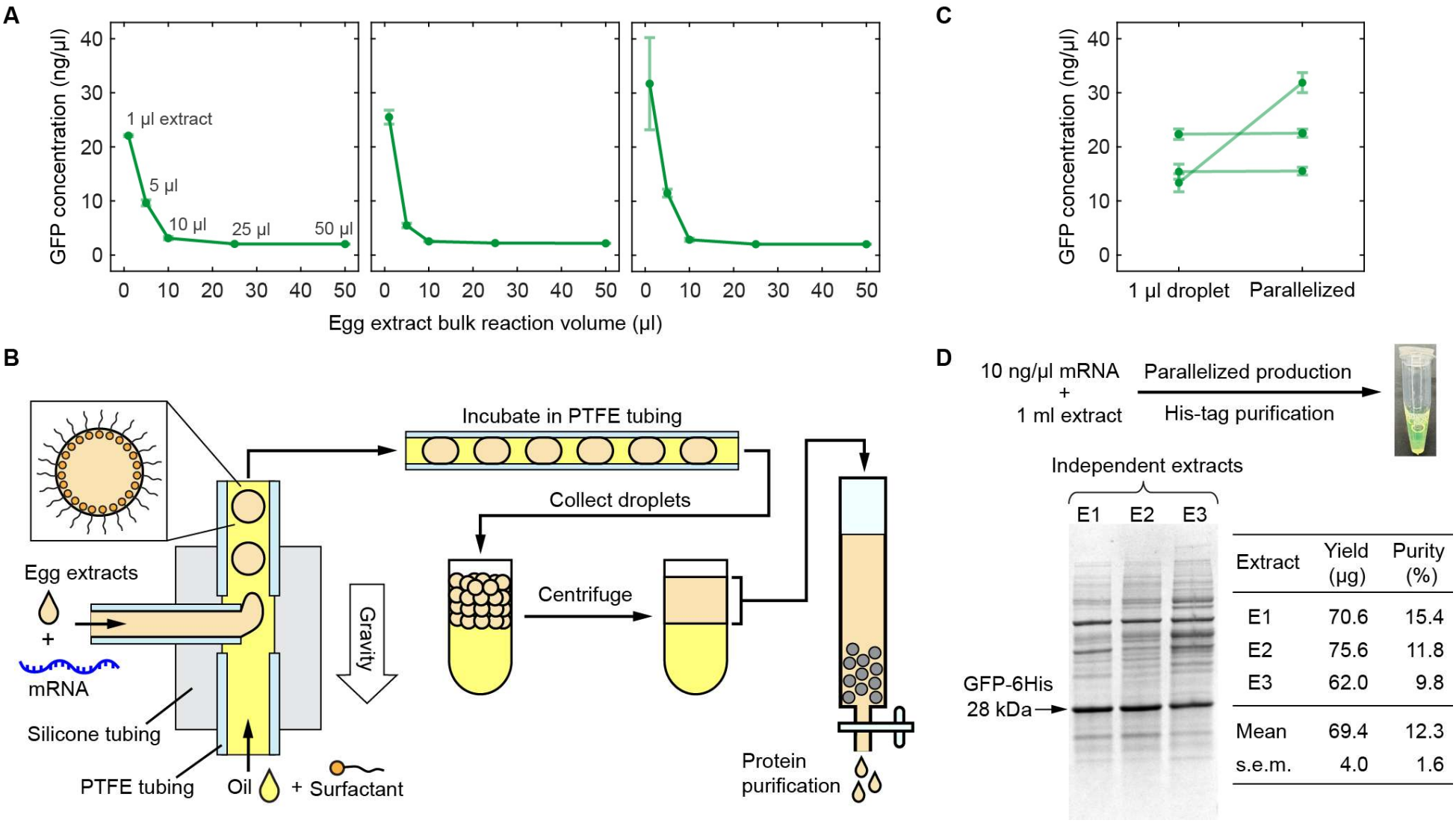
Preparative-scale GFP production by parallelization. **(A)** Effect of bulk reaction volume on GFP yield in three independent *Xenopus* egg extract preparations, each with 10 ng µl^−1^ of input GFP mRNA. GFP concentration was measured at 19 h. Each curve represents an independent preparation. **(B)** Schematic of reaction parallelization into ∼1 µl droplets, followed by pooling and affinity purification. **(C)** Paired comparison of GFP concentration measured after the same period of incubation (18–20 h) in a single 1 µl droplet reaction and a parallelized 1 ml reaction from the same egg extract with 1 ng µl^−1^ revised GFP mRNA. Each pair of connected points represents an independent extract preparation. **(D)** Inputs, photograph of purified GFP-6His, and Coomassie-stained SDS-PAGE gel lanes showing purified GFP-6His from three independent production runs (E1–E3). The arrow marks GFP-6His. The table reports individual yields and purities, their means, and the corresponding s.e.m. (see Figure S2A,B and Table S2). Data points in panels A and C represent means of 3–8 technical replicates. Error bars indicate the standard error of the mean (s.e.m.).

We determined whether proteins produced through our method exhibited expected biological behavior, using Kinesin-1, Lamin B3, and Dasra A as examples. These proteins were selected to assess motor activity, nuclear-envelope targeting, and cell-cycle-dependent localization of a multiprotein-complex subunit, respectively. We assessed the purity of these preparations by gel densitometry (Figure S2C–F; Table S2). The Kinesin-1 preparation used in the motility assays had an estimated purity of ∼13%. GFP-Lamin B3 purity could not be reliably estimated because its band could not be unambiguously identified. The Dasra A preparation had an estimated purity of ∼26% after dialysis, before it was further concentrated and used for imaging. Kinesin-1 is a motor protein that walks toward the plus end of microtubules using the energy from adenosine triphosphate (ATP) hydrolysis. To better visualize Kinesin-1 motility, we replaced the GFP in an established human Kinesin-1-GFP construct^32^ with the bright, photostable green fluorescent protein mBaoJin^33^. We produced and purified the Kinesin-1-mBaoJin fusion protein (91 kDa), added it to interphase egg extracts, and monitored its movement by time-lapse confocal microscopy. Kinesin-1-mBaoJin walked along microtubules toward their plus ends, consistent with the expected Kinesin-1 motor behavior^34^ (Figure 4A,B; Movies S1 and S2). Its mean speed of 0.65 µm s⁻¹ was comparable to the 0.55 µm s⁻¹ reported for Kinesin-1-GFP in vitro^35^ (Figure 4B). *Xenopus* Lamin B3 is a nuclear lamina protein that localizes to the nuclear periphery^36^. We produced GFP-Lamin B3 (97 kDa), a recombinant protein that was previously purified from bacterial inclusion bodies using denaturation and refolding^37^. At elevated concentrations in egg extracts, this protein was reported to form puncta consistent with aggregation^37^. To limit potential aggregation, we added affinity beads to extracts before protein production to capture GFP-Lamin B3 as it was produced (Figure 4C). The captured protein was then eluted from the beads and dialyzed into storage buffer (see Methods). When added to fresh egg extracts, purified GFP-Lamin B3 localized to the nuclear periphery, as expected for Lamin B3 (ref. ^36^) (Figure 4C). *Xenopus* Dasra A is a subunit of the chromosomal passenger complex (CPC)^38^. The CPC localizes to the boundaries between microtubule asters in interphase^39,40^, and to chromosomes, centromeres, and spindle midzone microtubules during mitosis^38^. To test whether Dasra A produced through our workflow exhibits the expected localization dynamics, we fused mBaoJin to its N-terminus. We added purified mBaoJin-Dasra A (61 kDa) to fresh cycling egg extracts. Live imaging revealed dynamic localization patterns consistent with those described above for the CPC (Figure 4D–G). Thus, all three recombinant proteins obtained with our workflow exhibited behaviors consistent with their biological functions.

**Figure 4.**
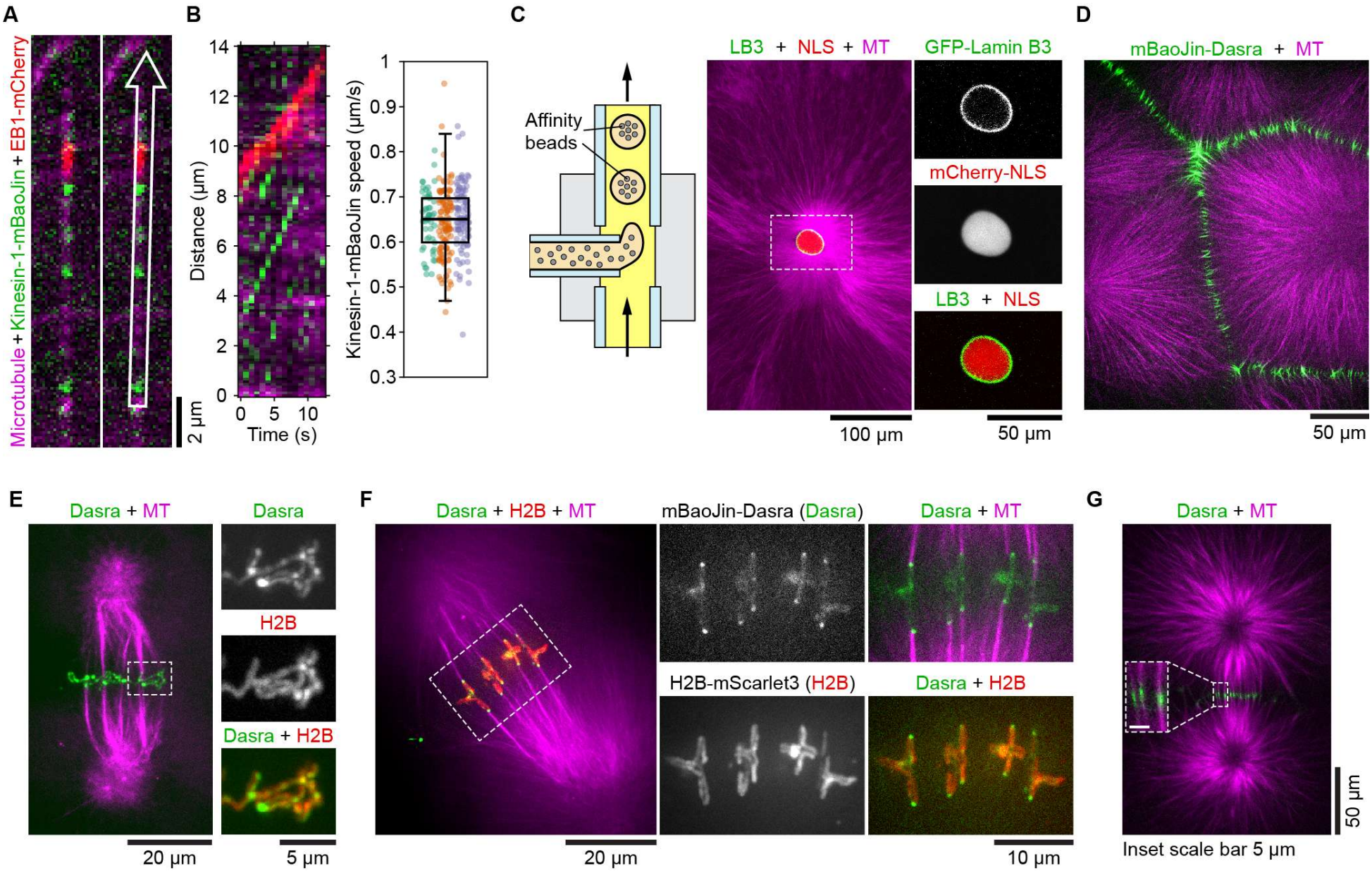
Recombinant proteins produced and purified using the *Xenopus* egg extract platform exhibit expected biological behavior. Purified target proteins were added to fresh egg extracts for imaging. **(A)** Left, a confocal image of Kinesin-1-mBaoJin (green) and EB1-mCherry (red) on a single microtubule (magenta) in an interphase extract. Right, the same image with an arrow indicating the position and direction of the scan line used to generate the kymograph in **B**. **(B)** Left, kymograph generated along the scan line indicated by the arrow in **A**. EB1-mCherry (red) marks the growing microtubule plus end, and Kinesin-1-mBaoJin (green) trajectories indicate that the motor moves along the microtubule toward its plus end, as expected. Distance zero corresponds to the arrow tail. Right, boxplot of Kinesin-1-mBaoJin speeds measured from 271 trajectories across three independently prepared extracts. Each point represents one trajectory, with colors distinguishing extracts (teal, 52; orange, 116; lavender, 103 trajectories). The box spans the 25th-75th percentiles of speed measurements from all pooled trajectories, with the central line indicating the median. Whiskers extend to the most extreme values within 1.5 times the interquartile range beyond the lower and upper box edges. **(C)** Left, schematic showing how bulk extract supplemented with affinity beads was divided into ∼1 µl droplets. Middle, a single confocal section of a *Xenopus* sperm-derived nucleus in a cycling egg extract during interphase. Right, magnified single-channel and merged views of the boxed region in the middle panel, showing that GFP-Lamin B3 is confined to the nuclear periphery, as expected. **(D)** mBaoJin-Dasra A localized to aster-aster boundaries in a cycling egg extract during interphase. **(E)** mBaoJin-Dasra A localized to chromosomes labeled with H2B-mScarlet3 in metaphase. **(F)** mBaoJin-Dasra A appeared as puncta at microtubule attachment sites on segregating chromosomes, consistent with centromeric localization in early anaphase. **(G)** mBaoJin-Dasra A localized to spindle midzone microtubules in late anaphase. Enlarged views of the boxed regions are shown on the right in **E** and **F** and as an inset in **G**. Independent extracts used for assays: *n* = 3 (for **A, B, D-G**) and *n* = 4 (for **C**). Image labels: LB3, GFP-Lamin B3; NLS, mCherry fused to a nuclear localization signal (mCherry-NLS); MT, microtubule; Dasra or mBaoJin-Dasra, mBaoJin-Dasra A; H2B, H2B-mScarlet3.

## Discussion

In this study, we developed a workflow for producing preparative quantities of recombinant proteins using cycling *Xenopus* egg extracts. We first characterized recombinant protein expression from added mRNA using small volumes of egg extracts (∼1 µl droplets). GFP expression was generally sustained for 14 h or longer (Figure 1), indicating that egg extract could remain productive for long durations without reagent replenishment. When compared with rabbit reticulocyte lysate and wheat germ extracts, *Xenopus* egg extracts showed longer production duration and higher final GFP concentrations (Figure 2), demonstrating the extracts’ capacity for protein production in small-volume batch reactions. To scale up production, we increased the bulk reaction volume but found that the endpoint GFP concentration declined (Figure 3A), a trend also reported in cell-free systems based on *E. coli*^41^, *V. natriegens*^42^, and tobacco BY-2 lysates^43^. Because small-volume droplet reactions gave the highest endpoint GFP concentration across the volumes tested (Figure 3A), we scaled up the total reaction volume by running hundreds of such droplet reactions in parallel and pooling the droplets into a bulk volume to recover the protein product. This parallelization strategy enabled preparative scale production using egg extracts, yielding ∼70 µg GFP per milliliter of extract (Figure 3). Finally, to determine whether the eukaryotic proteins obtained with our workflow were functional, we produced Kinesin-1 to represent motor proteins and ATPases, Lamin B3 to represent proteins with nuclear localization signals and those with lipid anchors that promote membrane association, and Dasra A to represent proteins with cell cycle-related functions. In our imaging assays, these recombinant proteins all exhibited behaviors consistent with their endogenous counterparts described in the literature (Figure 4). Thus, we demonstrated that *Xenopus* egg extracts are a practical source of recombinant protein reagents in preparative quantities.

Earlier studies established that recombinant proteins could be synthesized from added mRNA in *Xenopus* egg extracts and recovered by affinity purification, typically using reactions on the order of tens of microliters. For example, Greatwall kinase synthesized in 20 µl of egg extract was recovered on affinity beads and used to restore mitotic entry in a second extract depleted of Greatwall^44^. By scaling up the total reaction volume to milliliter levels, we extended the use of egg extracts from generating protein samples for individual assays to producing stocks of purified recombinant protein for use as research reagents (Figures 3D and 4).

The endpoint GFP concentrations measured in small-volume reactions (Figure 2C) place *Xenopus* egg extract productivity in the context of other batch systems and suggest two ways to increase preparative output—optimizing mRNA input and running more droplets in parallel. In the 20 h dose-response assay, the highest GFP concentrations in small droplets ranged from ∼100 to 450 ng µl^−1^ across four egg extract preparations (Figure 2C). These concentrations were on the same order of magnitude as the ∼225 ng µl^−1^ fluorescent EGFP reported for *Leishmania tarentolae* extract^45^ and the ∼400 ng µl^−1^ sfGFP reported for a reconstituted PURE system^46^, both in batch reactions supplied with preformed mRNA. Our preparative yield could be increased by adjusting the mRNA input, as the dose-response data (Figure 2C) suggest that the 10 ng µl^−1^ used in our demonstrative runs was not an optimal input concentration. Furthermore, because parallelization preserved the endpoint GFP concentration of small-droplet reactions (Figure 3C), increasing the number of droplets that we run in parallel could raise the total protein output.

We used a standard, inexpensive His-tag affinity method to recover recombinant proteins from egg extracts, but the preparations had limited purity (Figure 3D, Figure S2, and Table S2).

Binding of endogenous proteins to the nickel resin may partly explain the limited purity. Whether co-purifying proteins contributed to the observed localization of Lamin B3 or Dasra A remains unresolved (Figure 4C-G). Alternative affinity tags, such as glutathione S-transferase or Twin-Strep-tag, could improve selectivity. For GFP-Lamin B3, two bands migrated near the expected position of the 97 kDa fusion on the Coomassie-stained gel (Figure S2C, lane 13). We could not confidently assign either band to the fusion protein and therefore did not estimate its purity by gel densitometry. An anti-GFP immunoblot would help identify the band. Based on GFP fluorescence, we estimated a stock concentration of ∼82 ng µl⁻^1^ after dialysis and a recovery of ∼18 µg per ml of extract (Table S2). Attempts to concentrate the preparation led to loss of GFP-Lamin B3. The dialyzed stock was sufficiently concentrated for direct use in the nuclear localization assay (Figure 4C). The workflow’s applicability to larger proteins, transmembrane proteins, and a broader range of non-amphibian targets remains to be established, as does its ability to co-express and purify multiprotein complexes. Nevertheless, all three recombinant proteins obtained with our workflow exhibited the expected motility or subcellular localization in our functional assays (Figure 4).

For laboratories that already prepare *Xenopus* egg extracts, our workflow offers a practical way to produce purified recombinant proteins in-house. At approximately US$0.02 per µl of reaction, the estimated cost of preparing egg extract was about one-tenth of the kit reagent cost per µl for the two commercial systems we tested (Table S1). The five-day GFP workflow required about 6.7 h of hands-on work, comparable to the 4.3–7.9 h required for bacterial GFP production and purification in our laboratory (Figure 1A and Table S4). For laboratories that do not prepare their own extracts, frozen stocks could make the workflow accessible if cycling extracts remain productive after thawing. Frozen stocks would also let laboratories schedule production independently of egg collection and save unused extract from other experiments for later protein production. Previous studies show that egg extracts can retain or recover specific activities after thawing. Metaphase-arrested (CSF) egg extracts retained spindle assembly activity after freezing and thawing^47^. A separate egg extract preparation recovered part of its translation activity after thawing and supplementation^21^. Thus, a promising future direction is to develop ways to preserve the protein production capacity of cycling extracts after freeze-thaw.

## Conclusion

In summary, we developed a five-day workflow that yields preparative-scale quantities of purified recombinant proteins using *Xenopus* egg extracts. This workflow repurposes egg extracts for preparative protein production, extending their use beyond biochemical reconstitution. More broadly, it expands the choice of eukaryotic cell-free systems in a field where no single platform is optimal for every protein target.

## Methods

### Preparation of *Xenopus* egg extracts

Adult female *Xenopus laevis* were obtained from Xenopus 1, Inc. (Dexter, Michigan, USA) and maintained under University of Southern California Institutional Animal Care and Use Committee protocol 21338. Three to ten days before egg collection, mature female *Xenopus laevis* frogs were each primed with 75 IU of pregnant mare serum gonadotropin (PMSG; BioVendor, RP1782725000). Egg laying was induced by injection of 500 IU human chorionic gonadotropin (hCG; Merck Animal Health, 133754) per frog. Eggs were collected 16-18 h later in egg laying buffer (100 mM NaCl, 2 mM KCl, 1 mM MgSO₄, 2.5 mM CaCl₂, 0.5 mM HEPES and 0.1 mM EDTA, pH 7.4). Each independent extract preparation used eggs from one frog.

Cycling extracts were prepared as previously described^48^ with the modifications that eggs were collected in egg laying buffer, activated with calcium ionophore, and incubated entirely at room temperature before centrifugal lysis. Briefly, eggs were dejellied for up to 5 min in 2% (w/v) L-cysteine dissolved in a salt buffer (100 mM KCl, 1 mM MgCl₂, 0.1 mM CaCl₂), adjusted to pH 7.8. Eggs were washed four to five times with 900 ml total 0.2× MMR (20 mM NaCl, 0.4 mM KCl, 0.2 mM MgCl₂, 0.4 mM CaCl₂, 1 mM HEPES and 0.02 mM EDTA, pH 7.8), activated for 2 min in 100 ml 0.2× MMR containing 0.5 µg ml^−1^ calcium ionophore (Enzo Life Sciences, 50-201-0349), and washed with 800 ml Extract Buffer (XB) (100 mM KCl, 0.1 mM CaCl₂, 1 mM MgCl₂, 10 mM HEPES-KOH and 50 mM sucrose, pH 7.7). Activated eggs were packed in 14 ml round-bottom tubes at room temperature by centrifugation at 150*g* for 40 s followed by 600*g* for 20 s using an accuSpin 8C clinical centrifuge equipped with a swinging-bucket rotor (Thermo Fisher Scientific, 75-008-821). The buffer overlying the packed eggs was removed. The packed eggs were incubated at room temperature until 20‒30 min after activation. Based on the volume of the packed eggs, leupeptin, pepstatin A and chymostatin were each added at 10 µg ml^−1^, and cytochalasin B was added at 5 µg ml^−1^. Eggs were crushed at 16,000*g* for 10 min at 2 °C using a Beckman JS-13.1 rotor in a Beckman Avanti JXN-26 centrifuge. Crude extracts were recovered in a syringe by side-puncturing the centrifuge tube with an 18-gauge needle and held on ice for up to 5 h before use.

Interphase-arrested extracts (referred to as interphase extracts in the text) were prepared as described previously^49^. Briefly, eggs were dejellied in 2% (w/v) L-cysteine dissolved in water, pH 8.0, for no more than 5 min, washed with 0.2× MMR and then with egg lysis buffer (250 mM sucrose, 10 mM HEPES, 50 mM KCl, 2.5 mM MgCl₂ and 1 mM DTT, pH 7.7). Eggs were packed at 400*g* for 60 s and supplemented with 5 µg ml^−1^ each aprotinin, leupeptin and cytochalasin B, and 50 µg ml^−1^ cycloheximide after removing the overlaying buffer. Eggs were crushed at 12,000*g* for 15 min at 4 °C. Crude extracts were held on ice for up to 1 h before use.

### Microscopy

Widefield epifluorescence microscopy was used to quantify fluorescence intensity in extracts and buffer samples. Samples were either deposited in 96-well plates and overlaid with mineral oil (Sigma, 330760-1L) or loaded into polytetrafluoroethylene (PTFE) tubing submerged in mineral oil for imaging. Images were acquired using a 5× objective with 0.15 numerical aperture (NA) and a Leica K8 sCMOS camera connected to a Leica DMi8 inverted microscope, or using a 4× objective with 0.2 NA and Hamamatsu Orca Flash 4 LT Camera connected to a Nikon Ti2-E inverted microscope.

Confocal microscopy was used to image fluorescent recombinant proteins produced and purified using the platform described in the main text. The glass surfaces of glass-bottom dishes (Cellvis, D35-20-1.5-N) were passivated with Aquapel (PGW Auto Glass, LLC, Cranberry Twp, PA) or 909-FluoroCoat (RAN Biotechnologies). *Xenopus laevis* egg extract samples were deposited on the treated surfaces and overlaid with mineral oil for imaging. Images were acquired using a Nikon Ti2-E inverted microscope equipped with 20× (0.8 NA) air and 60× (1.42 NA) oil-immersion objectives, a Yokogawa CSU-X1 spinning disk confocal module and a Photometrics Prime BSI Express sCMOS camera.

The Leica microscope was controlled by the LAS X software. The Nikon microscope was controlled by the NIS-Elements software. Both microscopes were equipped with the Sedat Quad filter sets (Chroma Technology, ET 89000).

### DNA constructs and mRNA preparation

Two DNA constructs encoding GFP were used. GFP version 1 was used for characterizing protein production in cycling extracts and benchmarking (Figures 1C–E, 2A–C, and 3A). GFP version 2, which encodes the revised GFP-6His mRNA, was used for all experiments involving parallelized reactions.

GFP version 1 was a plasmid constructed by inserting a sequence encoding GFP with a C-terminal six-histidine (6His) tag downstream of the SP6 promoter in the pCS2 plasmid backbone using Gibson Assembly Master Mix (New England Biolabs, E2611L). The complete annotated plasmid sequence is provided in Supplementary Data 1.

GFP version 2 was a linear DNA construct synthesized by Twist Bioscience. This linear construct contained, in 5’-to-3’ order, a T7 promoter, a CleanCap AG-compatible transcription initiation sequence, the *Xenopus laevis* β-globin 5’ UTR, a Kozak sequence, a coding sequence for GFP with a C-terminal 6His tag, and the *Xenopus laevis* β-globin 3’ UTR, with pCS2-derived sequences flanking the cassette as padding. The revised GFP mRNA was synthesized from the GFP version 2 construct. The complete annotated DNA sequence is provided in Supplementary Data 1.

A linear DNA construct encoding 6His-mBaoJin-Dasra A (referred to in the text as mBaoJin-Dasra A) was synthesized by Twist Bioscience. The construct contained, in 5’-to-3’ order, a T7 promoter, an AG initiation sequence, the *Xenopus laevis* β-globin 5’ UTR, the fusion coding sequence and the β-globin 3’ UTR. The T7 promoter and AG initiation sequence were included for use with the HiScribe T7 mRNA Kit with CleanCap Reagent AG (New England Biolabs, E2080S). From N to C terminus, the encoded fusion protein comprised a 6His tag, a GGGGS linker, mBaoJin, a GGSGGSGS linker and *X. laevis* Dasra A. The Dasra A coding sequence corresponded to the annotated CDS of NCBI RefSeq accession NM_001092946.1. The complete annotated DNA sequence is provided in Supplementary Data 1.

A pCS2-T7AG-6His-mBaoJin-Dasra A plasmid was generated by cloning the synthetic 6His-mBaoJin-Dasra A construct described above into pCS2 using Gibson assembly with the primers 5’-aggtgtgggaggttttttaattcg-3’ and 5’-gttccctaaacgagcattgc-3’ for the pCS2 vector and 5’-taagcaatgctcgtttagggaaccg-3’ and 5’-gaattaaaaaacctcccacacctccc-3’ for the Dasra insert. The resulting plasmid contained a T7 promoter, a CleanCap AG-compatible initiation sequence and the 6His-mBaoJin-Dasra A coding sequence flanked by the *Xenopus laevis* β-globin 5’ and 3’ UTRs. The complete annotated plasmid sequence is provided in Supplementary Data 1.

A linear DNA construct encoding H2B-mScarlet3 was synthesized by Twist Bioscience with the same flanking sequences as the mBaoJin-Dasra A construct described above. The encoded fusion protein comprised full-length *Xenopus laevis* histone H2B fused to mScarlet3 (ref. ^50^).

The *X. laevis* H2B coding sequence corresponded to the annotated CDS of GenBank accession BC077399.1. The complete annotated DNA sequence is provided in Supplementary Data 1.

A plasmid encoding EB1-mCherry-6His was constructed from a pET21a-EB1-GFP plasmid (a gift from Dr. Yixian Zheng in the Department of Embryology, Carnegie Institution for Science) by replacing the GFP with mCherry using Gibson assembly. The construct encoded human EB1, with a coding sequence corresponding to the annotated CDS of NCBI RefSeq accession NM_012325.3. The complete annotated plasmid sequence is provided in Supplementary Data 1.

A pET21a-GFP-6His plasmid was constructed from the pET21a-EB1-GFP plasmid by deleting the EB1 coding sequence using Gibson assembly, retaining GFP with a C-terminal 6His tag. The complete annotated plasmid sequence is provided in Supplementary Data 1.

A plasmid encoding GST-mCherry-NLS from previous work^51^ was used to produce the nuclear marker referred to in the text as mCherry-NLS. From N to C terminus, the encoded fusion protein included glutathione S-transferase (GST), mCherry and a nuclear localization signal (PKKKRKV). The complete annotated plasmid sequence is provided in Supplementary Data 1.

Plasmids encoding Kinesin-1-mBaoJin-6His and 6His-GFP-Lamin B3 were constructed by replacing the 6His-mBaoJin-Dasra A coding sequence in pCS2-T7AG-6His-mBaoJin-Dasra A with the respective fusion coding sequences using Gibson assembly. The Kinesin-1-mBaoJin-6His sequence was constructed using the Kinesin-1-GFP-6His sequence from the plasmid pET17_K560_GFP_His^32^ by replacing the GFP with mBaoJin. The pET17_K560_GFP_His plasmid was a gift from Ron Vale (Addgene plasmid # 15219 ; http://n2t.net/addgene:15219 ; RRID:Addgene_15219). Kinesin-1-mBaoJin-6His encoded human KIF5B residues 1-560 fused to mBaoJin and a C-terminal 6His tag. The 6His-GFP-Lamin B3 coding sequence was derived from the plasmid pDL5 (GFP-LB3 in pDEST17), a gift from Dr. Daniel L. Levy^37^. This fusion comprised an N-terminal 6His tag, GFP and full-length *Xenopus tropicalis* Lamin B3. The complete annotated plasmid sequences are provided in Supplementary Data 1.

The mBaoJin and mScarlet3 coding sequences in the constructs were codon-optimized for protein expression in *Xenopus*.

Two mRNA formats were used: mRNA with a 5’ Cap-0 structure and no 3’ poly(A) tail (hereafter Cap-0 mRNA), and mRNA with a 5’ Cap-1 structure and an enzymatically added 3’ poly(A) tail (hereafter Cap-1/poly(A) mRNA).

Cap-0 mRNA encoding GFP version 1 was used for all experiments preceding the introduction of the parallelized reaction scheme (Figures 1C–E, 2A–C, and 3A). The plasmid containing GFP version 1 was linearized at NotI site and transcribed using the mMESSAGE mMACHINE SP6 Transcription Kit (Thermo Fisher Scientific, AM1340). The resulting mRNA was purified using the MEGAclear Transcription Clean-Up Kit (Thermo Fisher, AM1908) before use in egg extracts.

Cap-1/poly(A) mRNAs encoding GFP version 2, Kinesin-1-mBaoJin-6His, 6His-GFP-Lamin B3 and 6His-mBaoJin-Dasra A were used for parallelized protein production. The corresponding DNA templates were amplified by PCR using PrimeSTAR Max DNA Polymerase Ver.2 (Takara Bio, R047A), with the primers 5’-tgcctaatgggaggtctatataagc-3’ and 5’-gccgcgaattaaaaaacctcc-3’. Purified PCR products were transcribed using the HiScribe T7 mRNA Kit with CleanCap Reagent AG (New England Biolabs, E2080S). The resulting mRNAs were purified using Monarch Spin RNA Cleanup Kit (New England Biolabs, T2050L), enzymatically polyadenylated using *E. coli* poly(A) polymerase (New England Biolabs, M0276S), and purified again before use in egg extracts. Cap-1/poly(A) mRNA encoding H2B-mScarlet3, used for chromosome labeling in Figure 4E,F, was prepared from the synthetic DNA construct using the same procedure.

### Protein gel analysis and quantification

Purified proteins were analyzed by SDS-PAGE using 10% or 4-12% Criterion XT Bis-Tris precast gels (Bio-Rad, 3450111 and 3450123, respectively), stained with Coomassie Brilliant Blue R-250 (Bio-Rad, 1610400) and imaged using a ChemiDoc XRS+ system (Bio-Rad). Bands were manually outlined in Fiji^52^, and raw integrated intensities were calculated by summing pixel values within each band region. Background intensity per pixel was estimated by averaging the mean pixel intensities of 10 rectangular regions in unloaded areas of the same gel. For each band, the mean background pixel intensity was multiplied by the number of pixels in the band region and subtracted from the raw integrated intensity of the band to obtain the background-corrected band intensity.

For all purified proteins except 6His-GFP-Lamin B3, purity was estimated by dividing the background-corrected integrated intensity of the target protein band by that of the corresponding gel lane and multiplying by 100. Each lane region was defined by a rectangle enclosing all visible protein bands. Protein yields and purity estimates are summarized in Table S2.

A dilution series of bovine serum albumin (BSA) was loaded on the same gel along with the unknown samples. All gel bands were quantified to obtain their background-corrected intensity values using the procedure described above. The BSA series was used to generate a standard curve relating the known BSA mass to the background-corrected BSA band intensity. Unknown protein masses were estimated from the corresponding standard curve (Figures S2 and S3).

Stock concentrations were estimated for each sample lane by dividing the inferred protein mass by the loaded sample volume and multiplying by the corresponding dilution factor. The stock concentration estimates from individual lanes of the same protein stock were then averaged to obtain the reported concentration.

### Protein expression and purification from bacteria

GFP-6His used for fluorescence standard curve calibration was expressed from pET21a-GFP-6His in *E. coli* BL21(DE3) cells (C2527I, NEB). A 4 ml starter culture was grown to an OD_600_ of approximately 0.5, transferred to 500 ml LB medium and grown to an OD_600_ of approximately 0.5. Expression was induced with 0.15 mM IPTG (Fisher Scientific, BP1755-1) overnight at 30 °C. Cells were harvested at 6,000*g* for 15 min at 4 °C, snap-frozen in liquid nitrogen and stored at −80 °C before purification. Cell pellets were thawed on ice and resuspended in approximately 40 ml lysis buffer per gram of wet pellet. Lysis buffer contained 50 mM Tris-HCl, 200 mM NaCl, 2 mM imidazole, 1% glycerol, 4 mM MgSO₄, 1 mM DTT and 1 mg/ml lysozyme (Thermo Fisher Scientific, 89833), pH 7.9, supplemented with cOmplete EDTA-free protease inhibitor cocktail tablets (Roche, 11873580001) and Benzonase nuclease (Sigma-Aldrich, E1014-25KU). Samples were incubated on ice for 30 min and sonicated for 6 min with alternating 3 s pulses and pauses. Lysates were clarified at 6,000*g* for 30 min at 4 °C and filtered through a 0.22 µm filter (VWR, 76479-016). Cleared lysates were incubated with 3 ml of 50% (v/v) nickel-NTA agarose slurry (QIAGEN, 30210) pre-equilibrated with the lysis buffer. Binding was performed in two successive batches for 1 h each at 4 °C with gentle agitation. Beads were washed twice with 25 ml of a buffer containing 20 mM Tris-HCl, 200 mM NaCl and 5 mM imidazole. GFP-6His was eluted with a buffer containing 20 mM Tris-HCl, 200 mM NaCl and 200 mM imidazole, pH 7.5. Eluted protein was exchanged into storage buffer containing 20 mM HEPES and 150 mM KCl, pH 7.7, using a PD-10 column (Cytiva, 17-0851-01) and concentrated with a 10 kDa-cutoff Pierce PES device (Thermo Fisher Scientific, 88517). The concentration of the purified GFP-6His was 11.834 µg µl^−1^, as determined using the protein gel densitometry described in the Protein gel analysis and quantification section (Figure S3A,B).

EB1-mCherry-6His and GST-mCherry-NLS were expressed in *E. coli* and purified by affinity chromatography following the procedures described previously^53^ for His-tagged and GST-tagged proteins, respectively. EB1-mCherry-6His was purified using Ni-NTA resin following the procedure for EB1-GFP, whereas GST-mCherry-NLS was purified using glutathione agarose and eluted with reduced glutathione. The concentrations of purified EB1-mCherry-6His and GST-mCherry-NLS were 6.544 and 6.336 µg µl^−1^, respectively, determined by protein gel densitometry as described in the Protein gel analysis and quantification section (Figure S3C,D).

### Quantification of protein mass using fluorescence microscopy

Because the small volume reaction droplets under oil could not readily be recovered for gel-based analysis, GFP quantities in those droplets were inferred from fluorescence microscopy measurements using standard curves relating GFP mass to fluorescence intensity. These curves were generated from dilution series of purified, bacterially expressed GFP-6His whose stock concentration had been determined by gel densitometry.

Standard curves relating GFP mass to fluorescence intensity were established separately in *Xenopus* egg extracts (XEE), rabbit reticulocyte lysate (RRL), wheat germ extract (WGE) and the protein storage buffer (10 mM HEPES, 300 mM KCl, 50 mM sucrose and 10% (v/v) glycerol, pH 7.7). A dilution series of purified *E. coli*-expressed GFP-6His, whose stock concentration had been determined by protein gel densitometry using methods described in the Protein gel analysis and quantification section, was prepared in each recipient lysate or buffer. The GFP concentration in each dilution sample of the dilution series for a given calibration system (XEE, RRL, WGE or the protein storage buffer) was calculated by the dilution ratios we used. GFP fluorescence intensity was measured by widefield epifluorescence microscopy, with samples either deposited as droplets or loaded into PTFE tubing.

For droplet measurements, each dilution was dispensed as 1 µl droplets. Each droplet fitted entirely within the field of view, allowing fluorescence from the entire droplet to be measured. The known GFP mass in each droplet was calculated from the GFP concentration of its corresponding dilution and the 1 µl droplet volume. Droplet regions were segmented using fluorescence signals in MATLAB (R2026a, MathWorks) and manually corrected where necessary. Integrated fluorescence was calculated by summing raw pixel intensities over the entire droplet region. Known GFP masses were plotted against mean integrated fluorescence across technical replicates and fitted by linear regression to establish the standard curve (Figure S4A-D,F). Unknown samples were imaged as 1 µl droplets under the same conditions the standard dilution droplets were imaged. Their fluorescence was converted to GFP mass using the standard curve for the same lysate or buffer obtained under the same imaging settings (Figure S4A-D,F). GFP concentration in each unknown sample was calculated by dividing the standard curve-inferred mass by the sample volume, which was 1 µl for all droplets in this type of assay. For the XEE production time courses in Figure 1D, fluorescence was converted to GFP concentration using the 800 ms XEE standard curve (Figure S4A). The 100 ms XEE standard curve (Figure S4B) was used for the XEE measurements in Figures 2A–C and 3C. The highest XEE GFP concentration plotted in Figure 2C (approximately 452 ng µl^-1^ after baseline subtraction) was estimated by extrapolating the linear fit beyond the highest GFP standard (393 ng µl^-1^). RRL measurements in Figure 2A,C were quantified using the RRL standard curve (Figure S4C), and WGE measurements in Figure 2B,C were quantified using the WGE standard curve (Figure S4D). After conversion to GFP concentrations, selected curves were shifted to set their baselines to zero. For the XEE production time courses (Figure 1D) and the RRL-XEE and WGE-XEE time course comparisons (Figure 2A,B), the mean GFP concentration at the first recorded time point was subtracted from all values in each corresponding curve. For each 20 h endpoint dose-response curve (Figure 2C), the mean GFP concentration at the no-added-mRNA control (0 ng µl^−1^) was subtracted from all values in that curve. Standard errors of the mean (s.e.m.s) were converted from fluorescence units to GFP concentration units using the absolute slope of the corresponding intensity-to-concentration calibration and were retained unchanged after baseline subtraction. The concentration of XEE-purified 6His-GFP-Lamin B3 in Figure 4C was also estimated using this approach. Bacterially expressed and purified GFP-6His in the protein storage buffer was used to generate the standard curve (Figure S4F), and the purified 6His-GFP-Lamin B3 stock in the same buffer was measured as the unknown sample. Both standards and unknown samples were measured as 1 µl droplets. The GFP-equivalent mass in each unknown sample was inferred from the standard curve. The total fusion protein mass was calculated by dividing this value by the GFP mass fraction in 6His-GFP-Lamin B3. Dividing the resulting mass by the 1 µl droplet volume yielded the stock concentration (82 ng µl^−1^), which was used to calculate the amount of fusion protein added to extracts for imaging (1.6 ng µl^−1^).

For PTFE tubing measurements, each dilution was loaded into a length of 200 µm inner-diameter PTFE tubing (Avantor, MFLX06417-76) using vacuum suction. Sample-filled tubing was submerged in mineral oil in a petri dish (VWR, 25384-092) and imaged. The sample-filled lumen of the tubing was segmented using fluorescence signals. Integrated fluorescence was calculated by summing raw pixel intensities over a 400 µm-long segment of the sample, corresponding to a volume of 12.57 nl. The known GFP mass in each segment was calculated from the GFP concentration of its corresponding dilution and the 12.57 nl volume. Known GFP masses were plotted against mean integrated fluorescence across technical replicates and fitted by linear regression to establish the standard curve. To make it easier to read GFP concentration directly from integrated fluorescence, we plotted the same calibration in concentration units in Figure S4E by dividing the GFP mass of each standard by the 12.57 nl segment volume. Unknown samples were loaded and imaged using the same procedure and acquisition settings as the standards, and integrated fluorescence was measured over the same segment length. The GFP concentrations reported in Figure 3A were obtained by applying the calibration shown in Figure S4E to the integrated fluorescence of each unknown sample.

### GFP expression assays

For Figure 1C,D, XEE reactions contained Cap-0 GFP mRNA at a final concentration of 10 ng µl^−1^.

For Figure 2A,B, a single 20 µl RRL reaction mixture and a single 20 µl WGE reaction mixture were prepared using commercial kits (Promega, L4960 and L4380, respectively) following the manufacturer’s recommendations. The same Cap-0 GFP mRNA without a poly(A) tail was used to benchmark XEE, RRL and WGE. The manufacturer’s protocols for RRL and WGE do not specify Cap-1 capping or polyadenylation as requirements. For WGE, the potassium acetate concentration was optimized to 130 mM to maximize protein production following the manufacturer’s manual (Figure S5). To determine which mRNA input concentrations to use for the time course comparisons, we referred to the dose-response data in Figure 2C. A Cap-0 GFP mRNA concentration of 50 ng µl^−1^ was selected for RRL because it gave the highest GFP yield in RRL. A concentration of 25 ng µl^−1^ was selected for WGE because it gave the highest GFP yield in WGE. The same four independent XEE preparations, assayed on different days, were used for both comparisons. Each preparation was used to set up two 20 µl reaction mixtures. For the comparison in Figure 2A, Cap-0 GFP mRNA was added to one reaction mixture from each XEE preparation at a final concentration of 50 ng µl^−1^. The RRL reaction mixture was supplemented with the same mRNA concentration. For the comparison in Figure 2B, the other reaction mixture from each XEE preparation received Cap-0 GFP mRNA at a final concentration of 25 ng µl^−1^. The WGE reaction mixture was supplemented with the same mRNA concentration. From each 20 µl reaction mixture, multiple 1 µl droplets were dispensed into separate wells of a 96-well plate (Corning, 351172), with each droplet serving as a technical replicate. The droplets were overlaid with mineral oil. Within each comparison, droplets from all four XEE reaction mixtures and the single RRL or WGE reaction mixture were imaged using the same microscope. Each XEE plate remained on the microscope stage at room temperature for automated overnight time-lapse imaging. Following the manufacturer’s temperature recommendations, RRL plates were incubated at 30 °C and WGE plates at 25 °C in separate incubators. The RRL plate was temporarily removed for fluorescence imaging every 10 min over 3 h. The WGE plate was temporarily removed for fluorescence imaging every 10 min over 4 h. At each time point, the microscope automatically scanned all technical replicates on the plate, after which the plate was returned to its incubator. The RRL and WGE plates were then incubated overnight, and endpoint fluorescence was measured at 20 h. GFP concentrations were determined using the fluorescence calibration and analysis procedure described in the Quantification of protein mass using fluorescence microscopy section.

For the mRNA dose-response measurements (Figure 2C), the XEE, RRL and WGE reaction mixtures were prepared as described above, except that RRL and WGE reactions were prepared in 10 µl volumes. For each commercial system, the time-course and dose-response experiments used separate reaction mixtures prepared on different days from the same kit. Each reaction mixture contained the indicated concentration of Cap-0 GFP mRNA. For XEE, each independent extract preparation represented one biological replicate. At each mRNA concentration, multiple 1 µl droplets from each preparation were dispensed into separate wells of a 96-well plate before incubation, with each droplet serving as a technical replicate. The droplets were overlaid with mineral oil and incubated at room temperature on the microscope stage while fluorescence was recorded by automated time-lapse microscopy. Only the 20 h measurements from these XEE time courses were used for the dose-response plot in Figure 2C. The XEE time courses at 50 ng µl^−1^ Cap-0 GFP mRNA were also used for the comparison in Figure 2A, and those at 25 ng µl^−1^ were used for the comparison in Figure 2B. RRL and WGE reactions were incubated in PCR tubes (USA Scientific, 1402-3900) for 20 h at 30 °C for RRL and 25 °C for WGE. At 20 h, 1 µl aliquots from each RRL or WGE reaction mixture were dispensed as droplets into a 96-well plate for fluorescence imaging to quantify endpoint GFP expression. GFP concentrations were determined using the fluorescence calibration and analysis procedure described in the Quantification of protein mass using fluorescence microscopy section.

For GFP yield comparison across different bulk reaction volumes (Figure 3A), three independent XEE preparations were supplemented with 10 ng µl^−1^ Cap-0 GFP mRNA. Reactions of 1, 5, 10, 25 and 50 µl were incubated in PCR tubes under mineral oil at room temperature for 19 h. Endpoint GFP concentrations were determined using the PTFE-tube measurement and calibration procedure described in the Quantification of protein mass using fluorescence microscopy section.

### GFP production duration assay

For Figure 1E, egg extracts in each independent experiment were deposited as 1 µl droplets in 96-well plates, overlaid with mineral oil, and imaged over time using widefield epifluorescence. The analysis included 30 independent extract preparations, each with more than 13 h of recorded imaging and at least two technical replicates. To obtain the time course data for an extract, the mean GFP intensity for the extract at a given time point was calculated by averaging the whole-image mean pixel intensity across technical replicates. For some experiments, imaging did not commence immediately after reaction assembly, but the time delay between reaction assembly (t = 0) and the start of image acquisition was recorded. Production duration was defined as the elapsed time from reaction assembly (t = 0) to the time point at which the maximum mean GFP intensity was observed. For experiments with delayed imaging onset, this duration therefore included the initial period during which no fluorescence intensity data were recorded. Durations were rounded to the nearest minute and grouped as <14 h, 14-18 h, or >18 h.

### Assembly and operation of a droplet generator from off-the-shelf components

Egg extract droplets were generated using a vertically oriented T-junction droplet generator with a horizontal side inlet for extracts. Oil flowed upward against gravity from the lower inlet to the upper outlet, which was connected to the PTFE tubing for extract droplet incubation. The generator was assembled from PTFE and silicone tubing (Figure 3B, Figure S1).

The junction body was prepared from a 1 cm segment of silicone tubing (1.59 mm inner diameter, ID; 4.76 mm outer diameter, OD; Amazon, ASIN B0DSR5J8L6). Surface debris was first removed with adhesive tape (Office Depot, 812-10P). Under a stereoscope, a hole was punched through one side wall at the midpoint of the segment using a biopsy punch (World Precision Instruments, 504528). The punch was directed perpendicular to the tubing axis toward the center of the lumen and advanced through the near wall without puncturing the opposite wall.

The side inlet for extracts was a 15 cm length of PTFE tubing (101.6 µm ID, 406.4 µm OD; Avantor, MFLX06417-72). One end of this inlet tubing was inserted into the junction body directly through the hole produced by the biopsy punch. The other end was connected to a syringe.

The oil inlet was prepared from PTFE tubing (558.8 µm ID, 1066.8 µm OD; Avantor, MFLX06417-21). One end was cut obliquely with a razor blade to facilitate insertion through a 1 cm silicone sleeve (0.8 mm ID, 1.6 mm OD; Amazon, ASIN B0DSR272SD). The pointed PTFE end was passed through the sleeve and then trimmed to produce a blunt end. This sleeved end was inserted into the oil inlet end of the T-junction body at the bottom. The other end was connected to a syringe.

The oil outlet was also prepared from PTFE tubing (812.8 µm ID, 1422.4 µm OD; Avantor, MFLX06417-31). A 0.5 cm silicone sleeve (0.8 mm ID, 1.6 mm OD; Amazon, ASIN B0DSR272SD) was fitted over the end intended for insertion into the junction body using the same insertion and trimming procedure. The sleeved end of the oil outlet was inserted into the oil outlet side of the junction body at the top. The other end was connected to an extract droplet incubation tubing (812.8 µm ID, 1422.4 µm OD; Avantor, MFLX06417-31).

The positions of oil inlet and outlet tubing ends inside the T-junction body were adjusted to leave an approximately 2 mm gap between the facing PTFE ends, with the extract inlet centered within this gap (Figure S1A). The extract inlet tubing was inserted into the lumen just deep enough such that its opening was in the flow path of the oil. The oil used was heavier than the extracts, therefore both the buoyancy and flow from the oil helped shear the extract into droplets.

Extracts containing mRNA were held in a 1 ml syringe (Air-Tite, MS1; VWR, 76124-644) in an ice bath. 2% (w/w) PEG-head surfactant in fluorinated oil (Ran Biotechnologies, 008-FluoroSurfactant-2wtH-50G) was held at room temperature in a separate 5 ml Luer-Lok syringe (BD, 309646; Fisher Scientific, 14-829-45). The extracts and surfactant-containing oil were each delivered to the T-junction at 150 µl min^−1^ using an Inovenso IPS-14RS dual-channel syringe pump (Inovenso; Amazon, ASIN B095PKT3FD). The T-junction was first flushed with oil, and then supplied with both the extracts and oil. The extract was dispersed into approximately 1 µl droplets in the upward oil stream, and the resulting droplets entered the PTFE incubation tubing.

### Protein production and purification from *Xenopus* egg extracts

For parallelized protein production, Cap-1/poly(A) mRNA was added to 1 ml of fresh cycling egg extracts at the concentrations specified below for each protein. Approximately 1 µl droplets were generated from the prepared extract using the droplet generator described above (Figure 3B).

Droplets were incubated at room temperature in PTFE tubing for the durations specified below for each protein. After incubation, the droplets and oil were discharged into microcentrifuge tubes by gravity. The droplets were merged by three centrifugation pulses of approximately 2 s each, yielding an upper extract phase and a lower oil phase. The upper extract phase was recovered by pipetting. The oil was recovered for reuse, with a maximum of 10 uses in total.

For the paired comparison of single-droplet and parallelized reactions (Figure 3C), 1 µl control reactions (4-8 technical replicates) and one 1 ml parallelized reaction were prepared from each of three independent extract preparations, all with 1 ng µl^−1^ Cap-1/poly(A) GFP mRNA. The control reactions were deposited as droplets on a 96-well plate and imaged over time to monitor GFP expression. For each extract, both reaction formats were incubated for the same duration (18-20 h) before the endpoint GFP measurement. The droplets within each parallelized reaction were then merged and recovered. To measure endpoint GFP intensity, 1 µl aliquots of each recovered pool were imaged together with the corresponding controls on the same plate, using the same number of technical replicates for both formats. Imaging and quantification followed the procedures described in the GFP expression assays section and the Quantification of protein mass using fluorescence microscopy section.

All protein purification steps were performed at 4 °C or on ice. For 6His-mBaoJin-Dasra A, Kinesin-1-mBaoJin-6His, and 6His-GFP-Lamin B3, the same buffer was used for binding and washing (10 mM HEPES-KOH, 300 mM KCl, 0.1 mM CaCl₂, 1 mM MgCl₂, 50 mM sucrose and 20 mM imidazole, pH 7.7) (referred to as binding/washing buffer). Potassium salt-based elution buffers contained the same components as the binding/washing buffers except that the imidazole concentration increased to 200 mM for Kinesin-1-mBaoJin-6His and 6His-mBaoJin-Dasra A or 250 mM for 6His-GFP-Lamin B3. GFP-6His was purified using the NaCl-based buffers described below.

GFP-6His was produced in 1 ml of cycling egg extract containing 10 ng µl^−1^ mRNA for 20 h. 150 µl of Nickel-NTA agarose slurry (GoldBio, H-350-25) was loaded to a gravity-flow chromatography column (Bio-Rad, 7311550) and washed with 700 µl of XB buffer for three times. Recovered extract was added to the equilibrated beads, supplemented with 1 ml of XB buffer, and incubated for 1 h at 4 °C with rotation. After draining the extract by gravity, beads were washed four times with 750 µl of GFP wash buffer (20 mM HEPES, 200 mM NaCl and 15 mM imidazole, pH 7.5). Protein was eluted in five 500 µl fractions using GFP elution buffer (20 mM HEPES, 200 mM NaCl and 200 mM imidazole, pH 7.5). Pooled fractions were exchanged into GFP storage buffer (20 mM HEPES, 150 mM KCl and 10% glycerol, pH 7.7) using a PD-10 column (Cytiva, 17-0851-01) and concentrated using a 10 kDa-cutoff Pierce PES device (Thermo Fisher Scientific, 88517). The final volumes of the three GFP preparations were 85 µl, 60 µl, and 70 µl after concentration. Each concentrated protein sample was quantified using gel densitometry as described by the Protein gel analysis and quantification section (Figure S2A-B). The final yields and purity values are summarized in Table S2.

6His-mBaoJin-Dasra A was produced in 1 ml of cycling egg extract containing 20 ng µl^−1^ mRNA for 20 h. 200 µl of Nickel-NTA agarose slurry (GoldBio, H-350-25) was washed four times with 1 ml of the binding/washing buffer in a 2 ml microcentrifuge tube (Thermo Fisher, 3453PK), with centrifugation at 800*g* for 1 min and removal of the overlying buffer after each wash. Recovered extract was added to the equilibrated beads in the centrifuge tube and incubated for 2 h at 4 °C with rotation. Following binding, the mix was centrifuged at 800*g* for 1 min to pack the beads at the bottom, and the overlaying extract was removed. Beads were washed four times in the microcentrifuge tube with 1 ml of binding/washing buffer following the same procedure described above. The beads were then transferred to a gravity-flow chromatography column (Bio-Rad, 7311550) and washed four additional times with 750 µl of binding/washing buffer by gravity flow. Protein was eluted in five 500 µl fractions using the potassium salt-based elution buffer (defined above) containing 200 mM imidazole. The first elution was retained and dialyzed against protein storage buffer (10 mM HEPES, 300 mM KCl, 50 mM sucrose and 10% (v/v) glycerol, pH 7.7) using Slide-A-Lyzer MINI devices (Thermo Fisher Scientific, 88404). Dialysis was performed for three successive 2 h periods followed by overnight dialysis, with fresh storage buffer supplied at the start of each period. The total volume of the dialyzed sample was 340 µl. The dialyzed sample was used to quantify the purified protein yield (Table S2). For application in imaging assays in fresh extracts, 170 µl of the dialyzed sample was concentrated using the 10 kDa-cutoff Pierce PES device, yielding 85 µl of the concentrated sample at 212.7 ng µl^−1^. Both the unconcentrated and concentrated dialyzed protein samples were quantified using gel densitometry as described by the Protein gel analysis and quantification section (Figure S2C-D). Purified protein samples were aliquoted and stored at −80 °C before use.

Kinesin-1-mBaoJin-6His was produced in 1 ml of cycling egg extract containing 20 ng µl^−1^ mRNA for approximately 17.5 h. 50 µl of Ni Sepharose High Performance slurry (Cytiva, 17526801) was equilibrated using the same procedure described for 6His-mBaoJin-Dasra A. Recovered extract was added to the equilibrated beads and incubated overnight at 4 °C with rotation. Following binding, beads were collected and washed four times in the 2 ml microcentrifuge tube as described for 6His-mBaoJin-Dasra A. The beads were then transferred to a micro chromatography column (Thermo Fisher Scientific, 89879) and washed four additional times with 400 µl of binding/washing buffer, with centrifugation at 800*g* for 1 min per wash. Protein was eluted in four 200 µl fractions using the potassium salt-based elution buffer containing 200 mM imidazole. The first and second eluted fractions were pooled and dialyzed against the protein storage buffer as described for 6His-mBaoJin-Dasra A. 200 µl of the dialyzed samples was obtained. Dialyzed protein samples were quantified using gel densitometry as described by the Protein gel analysis and quantification section (Figure S2E-F). Purified protein samples were aliquoted and stored at −80 °C before use. The final yield was summarized in Table S2.

For 6His-GFP-Lamin B3 production, 15 µl of Ni Sepharose High Performance beads were loaded to a micro chromatography column (Thermo Fisher Scientific, 89879) and washed four times with 400 µl of XB buffer. The beads were resuspended in 10 µl of XB buffer and added to 1 ml of cycling egg extract containing 10 ng µl^−1^ 6His-GFP-Lamin B3 mRNA for droplet generation (Figure 4C). Extract was dispensed as approximately 1 µl droplets using the previously described T-junction, with 300 µm inner-diameter PTFE tubing (Avantor, MFLX06417-11) replacing the standard 100 µm tubing at the side inlet. The parallelized reaction was incubated for 13 h. After recovery, a further 10 µl of equilibrated bead slurry was added, and the extract was incubated for 1 h at 4 °C with rotation. Following this binding procedure, the extract was removed and the beads were washed four times in a 2 ml microcentrifuge tube and four times in a micro chromatography column following the same procedure described above. Protein was eluted twice with 200 µl of potassium salt-based elution buffer containing 250 mM imidazole, and the two eluted fractions were pooled and dialyzed against the protein storage buffer as described for 6His-mBaoJin-Dasra A. 220 µl of the dialyzed samples was obtained. Dialyzed protein samples were quantified using fluorescence microscopy as described by the Quantification of protein mass using fluorescence microscopy section (Figure S4F). Purified protein samples were aliquoted and stored at −80 °C before use. The final yield was summarized in Table S2.

### Imaging assays for assessing protein function

Purified recombinant proteins were added to fresh egg extracts and imaged by confocal microscopy as described in the Microscopy section. Microtubules were visualized with 300 nM SiR-tubulin (Cytoskeleton, Inc., CY-SC002).

For the Kinesin-1-mBaoJin assay (Figure 4A,B), purified Kinesin-1-mBaoJin-6His and EB1-mCherry-6His were added to interphase egg extracts at final concentrations of 2 ng μl^−1^ and 19 ng μl^−1^, respectively. Demembranated *Xenopus laevis* sperm nuclei were prepared as described by Deming and Kornbluth^54^ and added at approximately 80 sperm nuclei per microliter of extract. The assay was carried out at room temperature. Images were acquired using the 60× oil-immersion objective following the procedure described in the Microscopy section. Single confocal optical sections were acquired using the 60× oil-immersion objective at 818 ms per frame and 0.11 µm per pixel (Figure 4A). The kymograph (Figure 4B, left) was generated in Fiji with a 6-pixel-wide scan line and plotted using MATLAB (R2026a, MathWorks). For speed quantification (Figure 4B, right), clearly resolved Kinesin-1-mBaoJin trajectories spanning at least three frames were fitted manually with straight lines. The slopes were converted to speeds in µm s^−1^ using the spatial and temporal image calibrations. Each trajectory contributed one speed estimate. Measurements from three independently prepared interphase extracts assayed using the same purified Kinesin-1-mBaoJin preparation were pooled to calculate the overall mean speed and generate the plot.

For the GFP-Lamin B3 assay (Figure 4C), purified 6His-GFP-Lamin B3 and GST-mCherry-NLS were added to cycling egg extracts at final concentrations of 1.6 ng µl^−1^ and 12 ng µl^−1^, respectively. Demembranated sperm nuclei were added at approximately 80 per microliter. A single confocal optical section was acquired during interphase using the 20× objective.

For the mBaoJin-Dasra A assay (Figure 4D–G), purified 6His-mBaoJin-Dasra A was added to cycling egg extracts at a final concentration of 2 ng µl^−1^. Demembranated *Xenopus laevis* sperm nuclei were added at approximately 80 nuclei per microliter of extract. For interphase imaging (Figure 4D), three optical sections spaced 2 µm apart were acquired using the 20× objective and combined by maximum-intensity projection in Fiji. For metaphase and early anaphase imaging (Figure 4E,F), histone H2B-mScarlet3 mRNA was also added at 5 ng µl^−1^. Once H2B-mScarlet3 fluorescence was sufficient to visualize chromosomes, images were acquired at corresponding cell cycle stages using the 60× objective. Maximum-intensity projections of six (Figure 4E) or three (Figure 4F) optical sections spaced 2 µm apart were generated in Fiji. For late anaphase imaging (Figure 4G), a single confocal optical section was acquired using the 20× objective.

### Cost estimation

The cost of preparing *Xenopus* egg extracts was estimated based on supplier prices in November 2026. For each reagent or disposable item, the purchase price was divided by the package quantity and multiplied by the quantity used per preparation. Stock buffer costs were allocated according to the volume used. Frog acquisition costs were amortized over 20 preparations per animal, and 20 g of frog food was allocated to each preparation. Costs were estimated for 1 ml of extract, which was the typical volume recovered in each preparation.

The estimated total cost per 1 ml of extract was $19.89 USD. This total comprised $3.52 for frog acquisition and food, $7.47 for hormones, $3.02 for buffer components, $5.36 for calcium ionophore and inhibitors, and $0.52 for disposable supplies, including tubes, needles and syringes. DNA template preparation, RNA synthesis, droplet generation, protein expression, purification and protein quality control were excluded. Labor, equipment, animal housing facilities and institutional overhead were also excluded. Itemized costs and quantities are provided in Table S3.

For each system, we calculated the cost per microliter of reaction mixture. The cost of one XEE preparation was divided by 1000 µl, and each commercial kit price was divided by its stated capacity of 1500 µl of reaction mixture (30 × 50 µl reactions). Recorded kit prices were US$283 for WGE and US$256 for RRL. The comparison included frog acquisition, food and extract preparation for XEE, and kit reagents for the commercial systems. RNA synthesis, droplet generation, protein purification, protein quality control, labor and equipment were excluded. Comparative estimates are provided in Table S1.

For one complete run from DNA template to purified GFP using 10 µg of mRNA in 1 ml of *Xenopus* egg extracts (Figure 3D), the estimated materials cost was US$64.90, comprising US$3.52 for frog acquisition and food, US$16.38 for extract preparation, US$25.59 for poly(A) mRNA synthesis, US$2.34 for droplet generation and US$17.07 for protein purification. The estimate excludes protein gel analysis and the optional protein concentrator (10 kDa-cutoff Pierce PES device).

The tubing material cost of one new T-junction droplet generator was estimated at US$2.71. Costs were calculated from 1 cm of silicone tubing for the junction body (US$0.03537 per cm), 1.5 cm of silicone tubing for the two sleeves (1 and 0.5 cm; US$0.00998 per cm), and PTFE tubing for the extract inlet (15 cm; US$0.16831 per cm), oil inlet (approximately 10 cm; US$0.01172 per cm) and oil outlet (1 cm; US$0.01611 per cm).

To compare the XEE and bacterial workflows, we estimated the hands-on and total duration required for one researcher to produce one preparation of purified GFP from a verified DNA construct. Hands-on time included buffer preparation, sample transfers and column handling. Total time included hands-on time and waiting periods for culture growth, protein expression and centrifugation. Estimates are given in Table S4.

## Supporting information

Movie S1. Kinesin-1 motility on a single microtubule

Movie S2. Kinesin-1 motility on multiple microtubules

Supplementary Data 1. DNA sequences of plasmids and linear constructs

## Abbreviations

XEE: *Xenopus* egg extract;
RRL: Rabbit reticulocyte lysate;
WGE: Wheat germ extract.

## Supporting Information

Figures S1–S5 (droplet generator assembly schematic, protein gels and quantification, GFP calibration, and wheat germ extract optimization), Tables S1–S4 (protein yields and purity, costs, and workflow timing), and captions for Movies S1 and S2 (.docx)

Movie S1: Kinesin-1 motility along a single microtubule (.mp4)

Movie S2: Kinesin-1 motility along multiple microtubules (.mp4)

Supplementary Data 1: annotated GenBank sequences for the ten DNA constructs (.zip)

## Acknowledgements

We would like to thank Cornelius Gati, Matt Michael, and Xiaojiang Chen for their feedback on the manuscript. This work was supported by the University of Southern California faculty startup fund to X.C.

## Author Information

X.C., X.P. and L.J. conceived the study. X.P, L.J., M.L. and X.C. performed the experiments. X.C. and X.P. analyzed the data and jointly wrote the manuscript. X.C. supervised the project and acquired funding. X.P. and L.J. contributed equally to this work.

## For Table of Contents Only

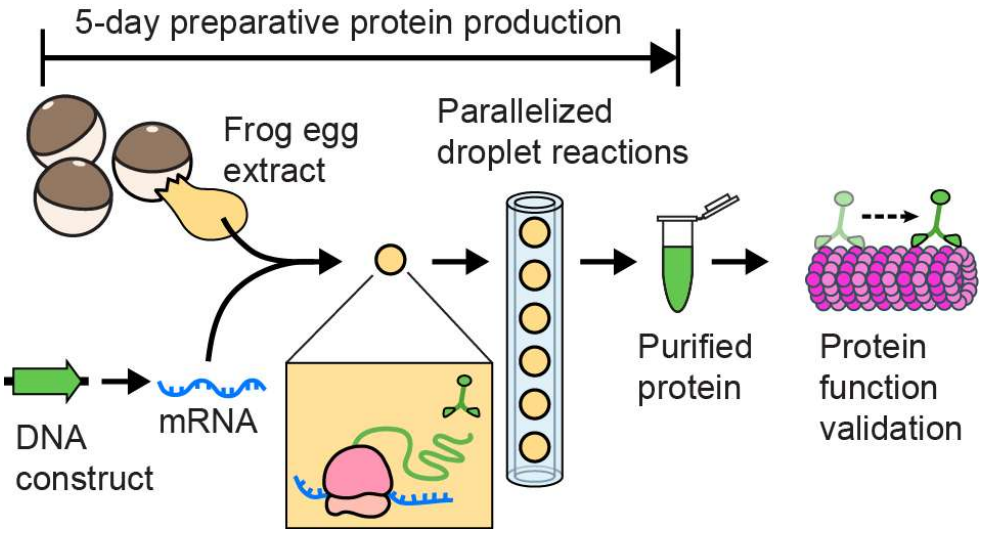

