## Supporting information for "Cell-free production and purification of eukaryotic proteins using *Xenopus* egg extracts"

*Correspondence: Xianrui Cheng (xianrui.cheng@gmail.com)


This document contains:

Figures S1–S5

Tables S1–S4

Captions for Movies S1 and S2

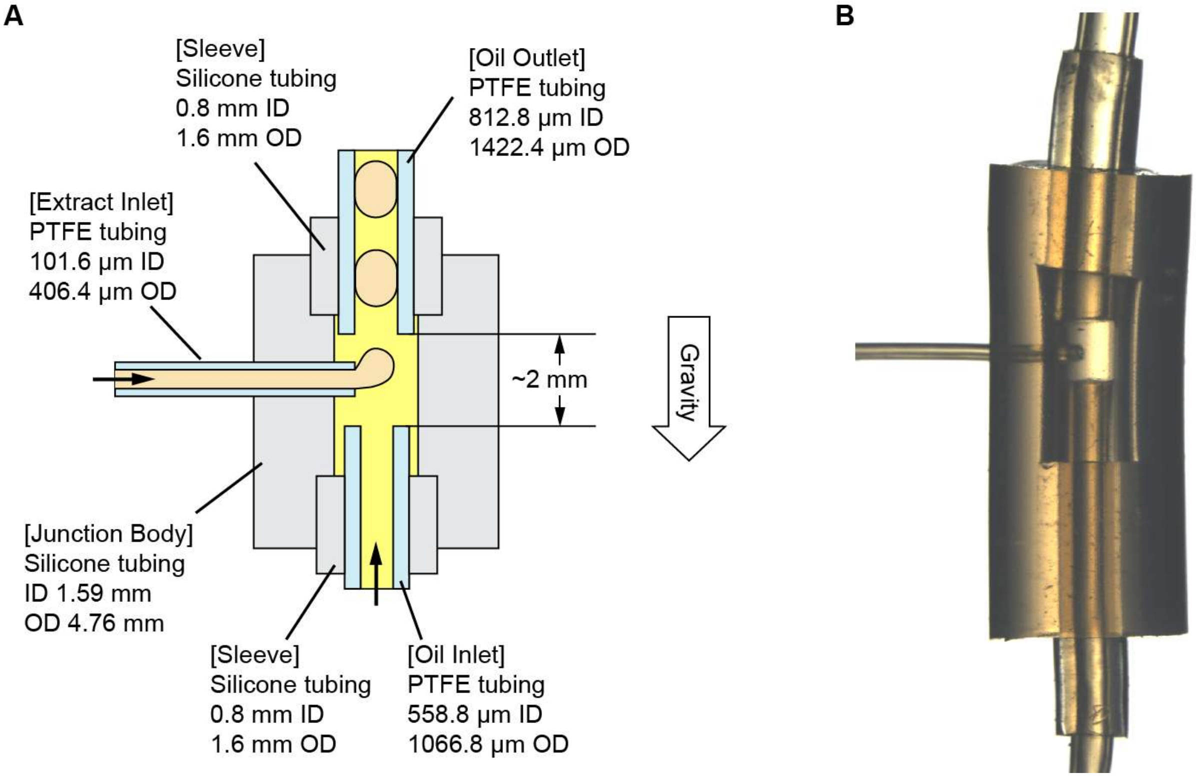


**Figure S1. T-junction droplet generator.** **(A)** Detailed construction schematic of the T-junction droplet generator illustrated in Figure 3B, showing the tubing dimensions, silicone sleeves and arrangement of the inlets and outlet. **(B)** Bright-field image of the assembled T-junction droplet generator corresponding to the schematic in **A**, showing the horizontal extract inlet and vertical tubing within the silicone junction body. Brightness was adjusted uniformly across the image.

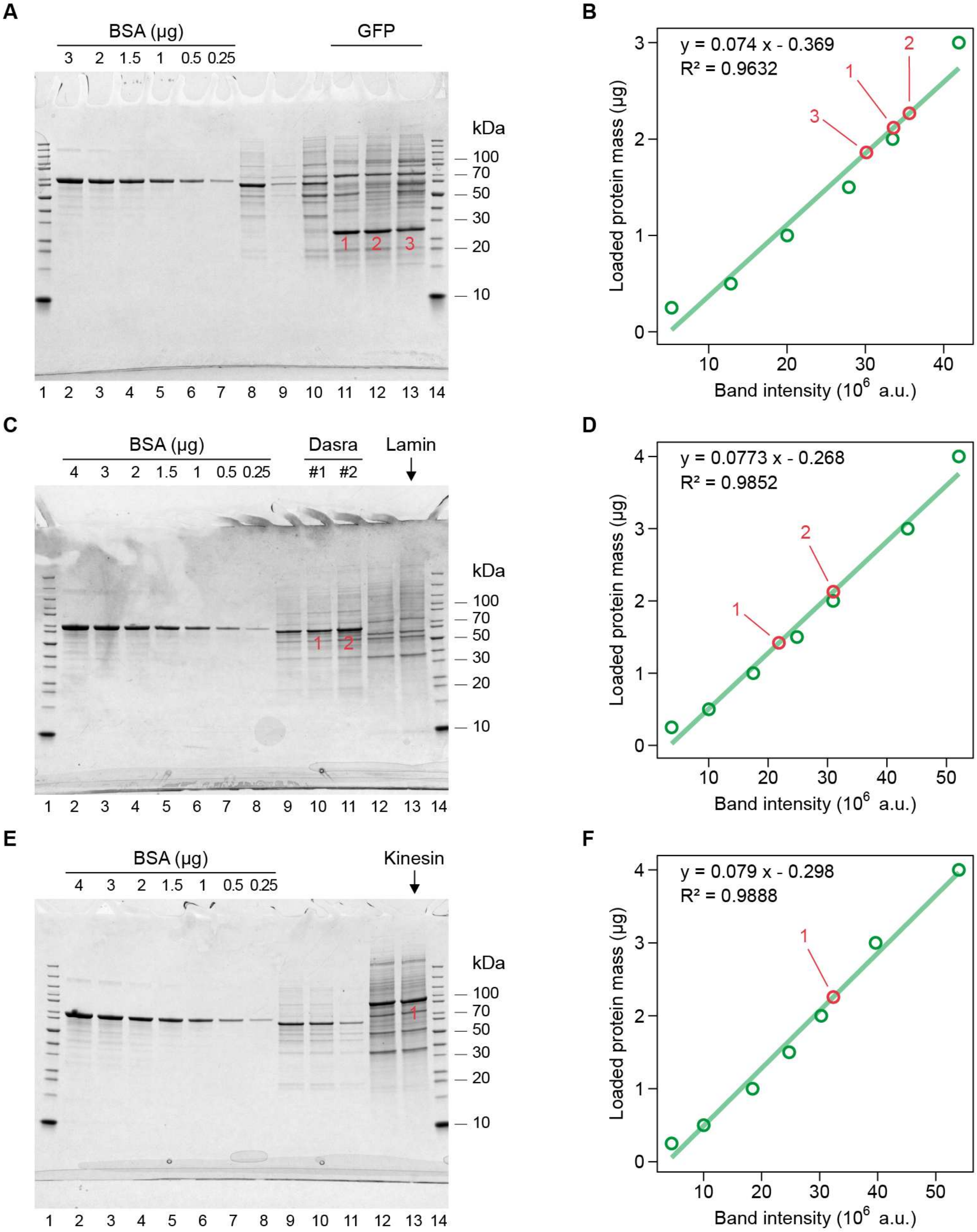



**Figure S2. SDS-PAGE and quantification of proteins purified from *Xenopus* egg extracts.** **(A)** Coomassie-stained SDS-PAGE showing bovine serum albumin (BSA) standards (lanes 2-7) and three independent preparations of purified and concentrated GFP-6His (28 kDa), loaded at 2.55, 1.80 and 2.10 µl in lanes 11, 12 and 13, respectively. **(B)** BSA standard curve and quantification of the GFP mass loaded in each sample lane in **A**. **(C)** Coomassie-stained SDS-PAGE showing BSA standards and 6His-mBaoJin-Dasra A (60.8 kDa) after dialysis (Dasra #1; 10 µl dialyzed sample loaded in lane 10) and concentration (Dasra #2; 10 µl loaded). The dialyzed preparation was split into two equal-volume samples. The first one was directly used for gel analysis (Dasra #1), and the other was concentrated from 170 to 85 µl to obtain the sample corresponding to Dasra #2. Lane 13 shows 6His-GFP-Lamin B3 (97 kDa) purification sample after dialysis. The 6His-GFP-Lamin B3 band could not be unambiguously identified, so a reliable gel-based purity estimate was not reported. **(D)** BSA-based quantification of the Dasra samples in **C**. **(E)** Coomassie-stained SDS-PAGE showing BSA standards and Kinesin-1-mBaoJin-6His (91.3 kDa) after dialysis (lane 13; 10 µl loaded). **(F)** BSA-based quantification of the Kinesin sample in **E**. BSA standards were loaded at 2 µl per lane. In all three gels, molecular mass markers occupy lanes 1 and 14. In the quantification plots, open green and red circles indicate BSA standards and target protein samples, respectively; each point corresponds to one band. Matching red numbers link protein bands to their corresponding quantified points in the panel pairs **A-B**, **C-D** and **E-F**. Lines show linear fits to BSA standard data.

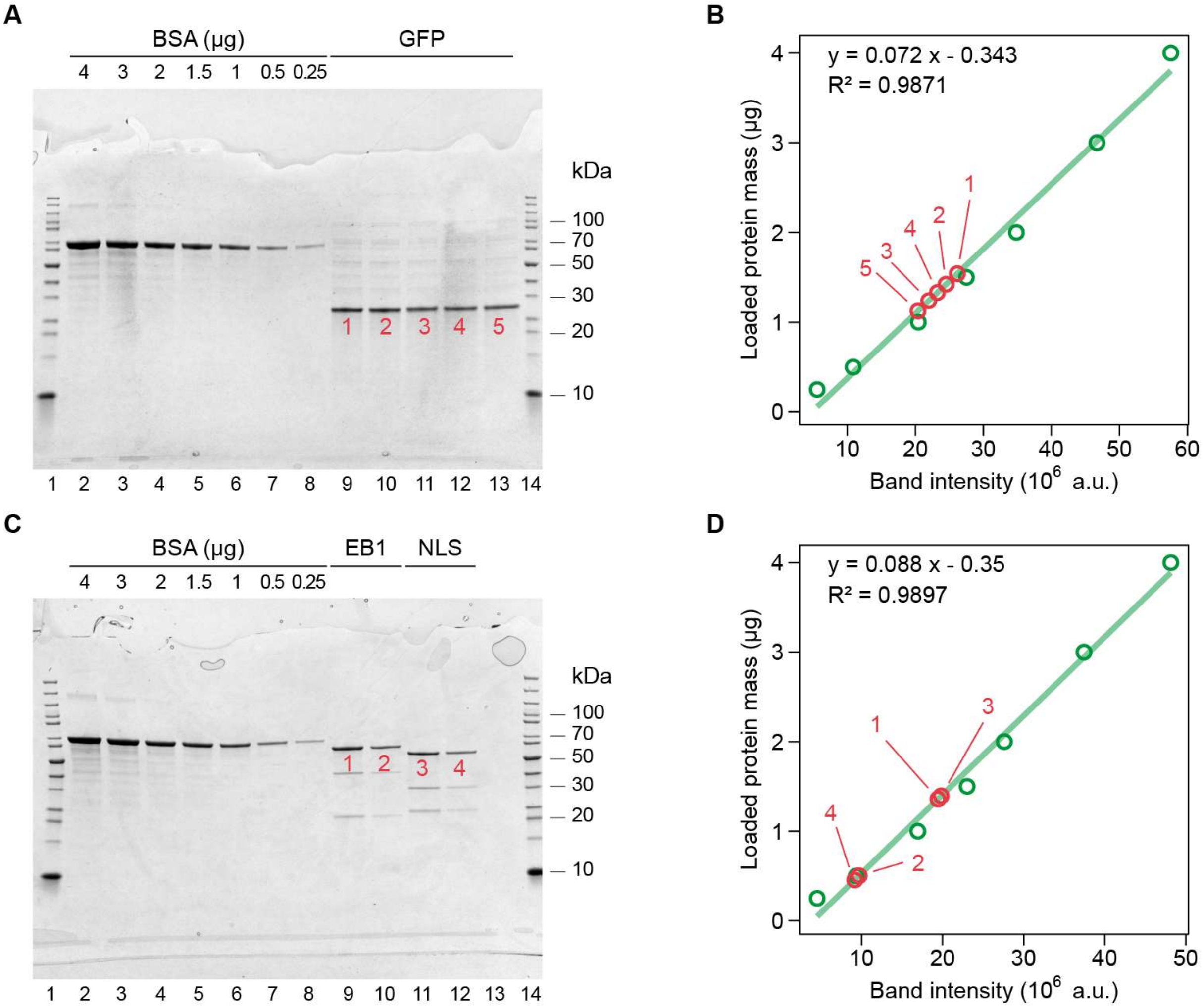


**Figure S3. SDS-PAGE and quantification of proteins purified from *E. coli*. (A)** Coomassie-stained SDS-PAGE showing bovine serum albumin (BSA) standards (lanes 2-8) and purified GFP-6His (28 kDa). The stock protein was diluted by 15-fold (lanes 9-10) and 20-fold (lanes 11-13). **(B)** BSA standard curve and quantification of the GFP mass loaded in each sample lane in **A**. **(C)** Coomassie-stained SDS-PAGE showing BSA standards and purified EB1-mCherry-6His (EB1; 58.1 kDa) and GST-mCherry-NLS (NLS; 55.4 kDa). Lanes 9 and 10 contain 10-fold and 25-fold dilutions of EB1, respectively; lanes 11 and 12 contain 10-fold and 25-fold dilutions of NLS, respectively. **(D)** BSA-based quantification of the EB1 and NLS samples in **C**. BSA standards and the diluted protein samples were loaded at 2 µl per lane. In both gels, molecular mass markers occupy lanes 1 and 14. In the quantification plots, open green and red circles indicate BSA standards and target protein samples, respectively; each point corresponds to one band. Matching red numbers link protein bands to their corresponding quantified points in the panel pairs **A-B** and **C-D**. Lines show linear fits to BSA standard data.

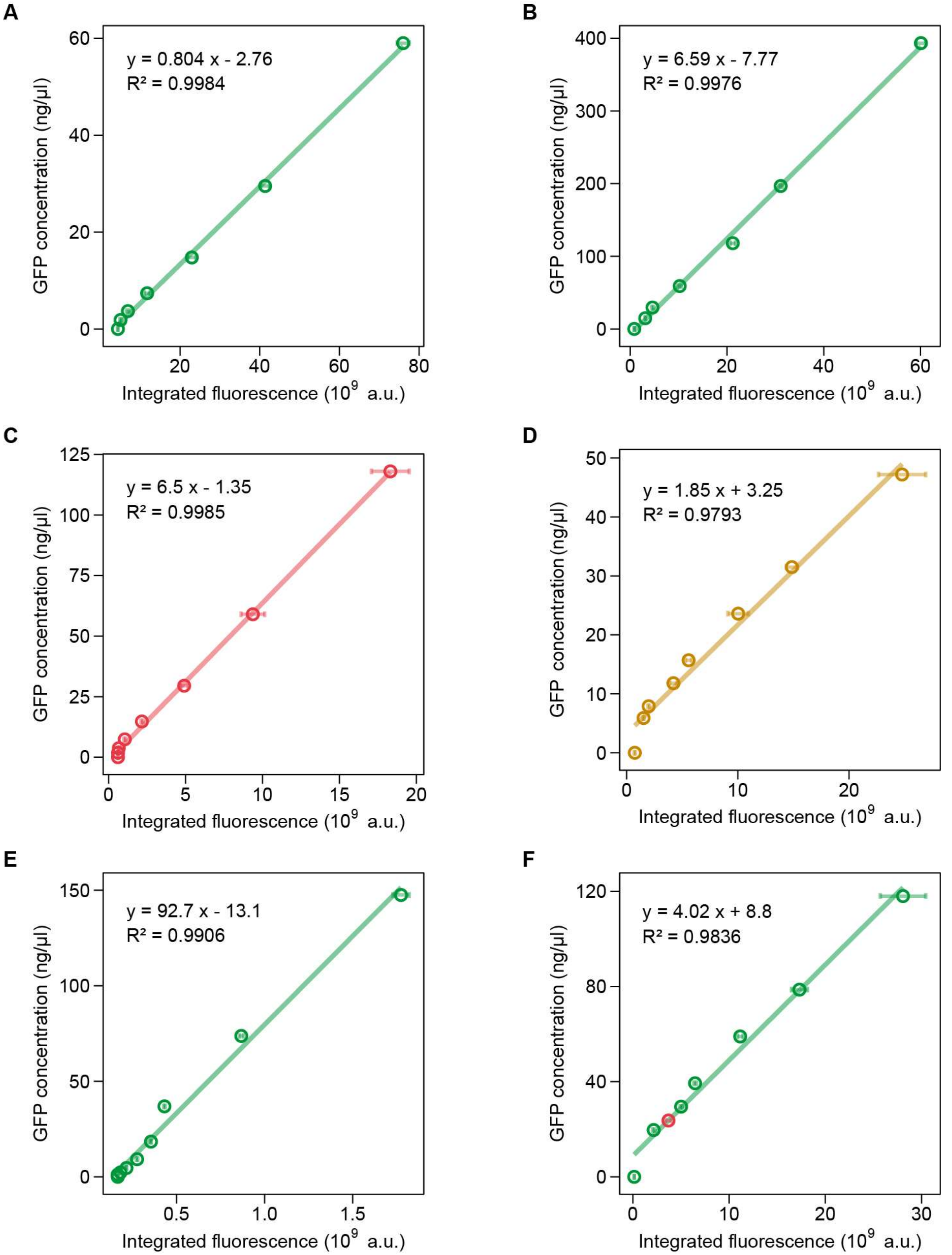


**Figure S4. GFP fluorescence calibrations for microscopy quantification. (A)** GFP standard curve in *Xenopus* egg extract imaged at 800 ms exposure, used to quantify GFP in Figure 1D.

**(B)** GFP standard curve in *Xenopus* egg extract imaged at 100 ms exposure, used to quantify GFP in Figures 2A–C and 3C. **(C)** GFP standard curve in rabbit reticulocyte lysate imaged at 800 ms exposure, used to quantify GFP in Figure 2A,C. **(D)** GFP standard curve in wheat germ extract imaged at 400 ms exposure, used to quantify GFP in Figure 2B,C. **(E)** GFP standard curve in PTFE tubing imaged at 50 ms exposure, used to quantify GFP in Figure 3A. **(F)** GFP standard curve in protein storage buffer imaged at 150 ms exposure, used to determine the concentration of purified GFP-Lamin B3 added to extracts for imaging in Figure 4C. Open circles and capped horizontal bars indicate mean integrated fluorescence ± s.e.m. In **F**, the open red circle and horizontal bar indicate the Lamin sample, with its inferred concentration expressed as GFP-equivalent concentration. Lines show linear fits to the mean fluorescence intensity of GFP standards. n = 3-4 technical measurements per condition.

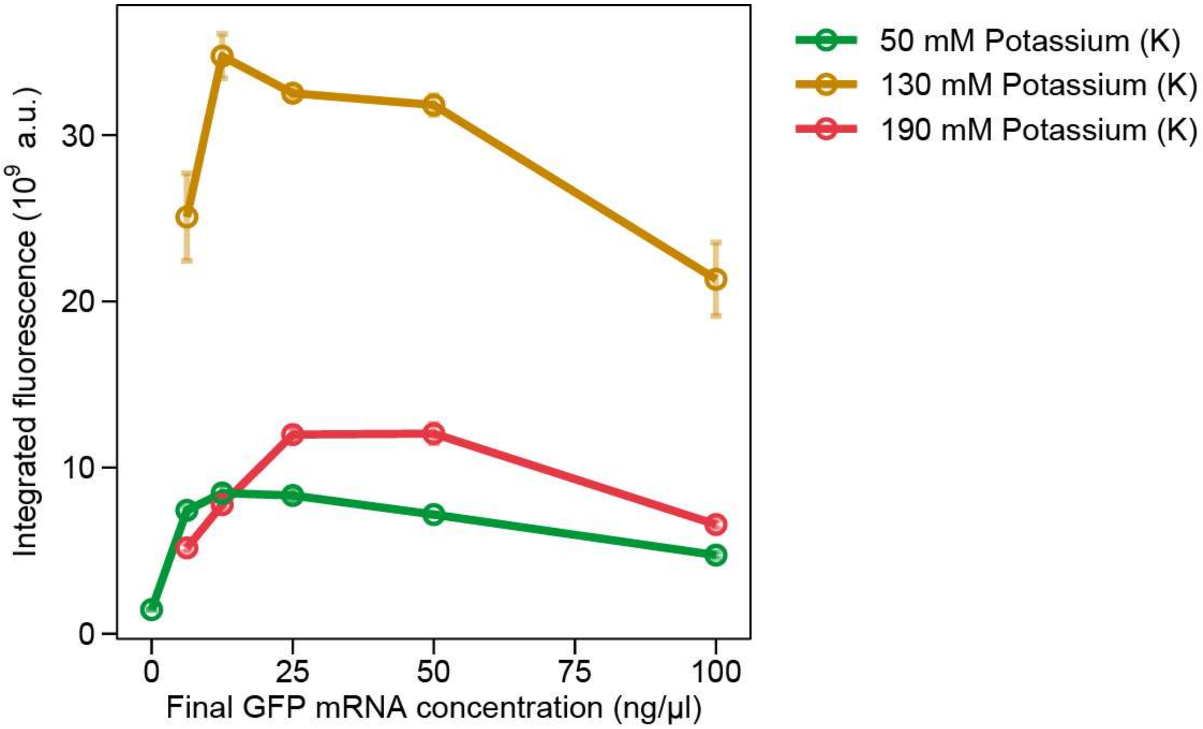


**Figure S5. Optimization of potassium and RNA concentrations in wheat germ extract reactions.** GFP fluorescence intensity of 1 µl wheat germ extract reaction mix at different GFP mRNA concentrations and nominal final potassium concentrations of 50 mM (green), 130 mM (brown) and 190 mM (red), after expression at 25 °C for 3.5 h. Open circles and capped vertical bars show mean integrated fluorescence ± s.e.m. n = 4 technical droplets per condition.

**Table S1. Comparison of materials costs for cell-free protein synthesis reactions.** Costs cover XEE preparation or commercial kit reagents only. Calculation details and exclusions are provided in Methods.

| System | Preparation / kit cost (US$) | Total reaction volume (µl) | Cost per 1 µl reaction (US$) |
|---|---|---|---|
| *Xenopus* egg extract (XEE) | 19.89 | 1000 | 0.0199 |
| Wheat germ extract (WGE) | 283.00 | 1500 | 0.1887 |
| Rabbit reticulocyte lysate (RRL) | 256.00 | 1500 | 0.1707 |

**Table S2. Summary of the proteins purified from *Xenopus* egg extracts.** Lamin concentration and yield are inferred from GFP fluorescence (see Methods). All samples were produced and purified from approximately 1 ml of egg extracts. Protein purity was estimated by gel densitometry as described in Methods.

| Purified protein | Size (kDa) | Concentration (ng/µl) | Volume (µl) | Total yield (µg) | Purity (%) |
| --- | --- | --- | --- | --- | --- |
| GFP-6His (Figure S2A lane 11) | 27.97 | 830.44 | 85 | 70.59 | 15.36 |
| GFP-6His (Figure S2A lane 12) | 27.97 | 1,259.66 | 60 | 75.58 | 11.80 |
| GFP-6His (Figure S2A lane 13) | 27.97 | 886.20 | 70 | 62.03 | 9.80 |
| 6His-mBaoJin-Dasra A (Dialyzed) (Figure S2C lane 10) | 60.82 | 141.95 | 340 | 48.26 | 26.23 |
| Kinesin-1-mBaoJin-6His | 91.28 | 225.68 | 200 | 45.14 | 12.91 |
| 6His-GFP-Lamin B3 | 97.03 | 81.97 | 220 | 18.03 | n.a. |

**Table S3. Itemized costs for preparing 1 ml of *Xenopus* egg extract.** Costs are based on November 2026 supplier prices and are reported in USD.

| Material | Package cost (US$) | Package quantity | Quantity used per 1 ml extract | Cost per 1 ml extract (US$) |
| --- | --- | --- | --- | --- |
| Female frog acquisition | 63.00 | 1 frog | 0.05 frog | 3.15 |
| Frog food | 332.00 | 40 lb | 20 g | 0.37 |
| hCG | 309.43 | 50,000 IU | 500 IU | 3.09 |
| PMSG | 292.00 | 5,000 IU | 75 IU | 4.38 |
| L-cysteine | 311.00 | 1,000 g | 4 g | 1.24 |
| Calcium ionophore | 180.18 | 10 mg | 0.05 mg | 0.90 |
| Sodium chloride | 133.02 | 10,000 g | 1.1688 g | 0.02 |
| Potassium chloride | 97.81 | 1,000 g | 8.97582 g | 0.88 |
| Magnesium chloride hexahydrate | 49.64 | 500 g | 0.28462 g | 0.03 |
| Calcium chloride dihydrate | 39.31 | 500 g | 0.0764504 g | 0.01 |
| EDTA (free acid) | 95.52 | 500 g | 0.0058448 g | <0.01 |
| HEPES | 87.77 | 500 g | 2.6213 g | 0.46 |
| Sucrose | 224.89 | 10,000 g | 17.115 g | 0.38 |
| Leupeptin | 185.00 | 25 mg | 0.07 mg | 0.52 |
| Pepstatin A | 165.00 | 25 mg | 0.07 mg | 0.46 |
| Chymostatin | 671.00 | 25 mg | 0.07 mg | 1.88 |
| Cytochalasin B | 229.00 | 5 mg | 0.035 mg | 1.60 |
| 14 ml culture tube | 96.50 | 500 tubes | 1 | 0.19 |
| Extraction needle | 14.07 | 100 needles | 1 | 0.14 |
| Extraction syringe (without needle) | 95.11 | 500 syringes | 1 | 0.19 |
| **Total** | | | | **19.89** |

**Table S4. Estimated hands-on time and total duration for *Xenopus* egg extract (XEE) and bacterial GFP production workflows.** Timing estimates are based on the use of desalting columns for buffer exchange in both workflows (see Methods) and assume frogs were PMSG-primed before the XEE workflow began. Protein yield, purity and final concentration were not matched between the two workflows.

| Stage | XEE hands-on time (h) | XEE total duration (h) | Bacterial hands-on time (h) | Bacterial total duration (h) |
| --- | --- | --- | --- | --- |
| Preparation | 3.6 | 23.6 | 1.7–3.4 | 22.4–31.9 |
| Protein expression and recovery | 0.7 | 20.7 | 0.1–0.2 | 12.1–16.2 |
| Protein recovery and purification | 2.1 | 5.1 | 2.2–4.0 | 7.7–9.5 |
| Desalting and buffer exchange | 0.3 | 0.5 | 0.3 | 0.5 |
| **Total** | **6.7** | **49.9** | **4.3–7.9** | **42.7–58.1** |

### Movie Captions

**Movie S1. Kinesin-1-mBaoJin molecules move along a single microtubule toward its plus end.** Each frame is a single confocal optical section. Related to Figure 4A,B.

**Movie S2. Kinesin-1-mBaoJin molecules move along multiple microtubules toward their plus ends.** Each frame is a single confocal optical section. Related to Figure 4A,B.
